# Childhood trauma and metabolic risk in women with fibromyalgia: insulin resistance and central adiposity in a trauma-exposed subgroup

**DOI:** 10.64898/2026.12.11.773319

**Authors:** Javeria Ali Hashmi, Yatin Pratap Singh, John D. Fisk, Cynthia Calkin

## Abstract

**Introduction:** Fibromyalgia lacks objective laboratory markers, and reported biomarker abnormalities have been inconsistent, possibly because abnormalities concentrate in subgroups that current diagnostic criteria do not distinguish.

**Objectives:** To test whether childhood trauma severity is associated with central adiposity and insulin resistance in women with fibromyalgia.

**Methods:** Forty-eight women with fibromyalgia completed clinical and psychological assessments and were compared with 22 age-matched healthy women on questionnaires and on a cued heat pain task. Women with fibromyalgia also underwent fasting blood sampling and anthropometric measurement and completed the Childhood Trauma Questionnaire.

**Results:** Among the 30 patients with blood data, 70% had elevated body mass index and 63% met criteria for insulin resistance. In the primary analysis, childhood trauma severity was associated with waist circumference, body mass index, fasting insulin, and insulin resistance (r = 0.60 to 0.70, n = 29), and these associations were largely unchanged after adjustment for lifestyle. Childhood trauma was not associated with C-reactive protein. In secondary analyses, waist circumference, body mass index, and insulin measures distinguished trauma-exposed from unexposed patients (AUC 0.78 to 0.93). Patients did not differ from controls in pain threshold or tolerance but reported greater pain when delivered heat exceeded the cued intensity, and the magnitude of this response was associated with symptom severity (r = 0.49, n = 29) independently of metabolic measures.

**Conclusion:** These preliminary findings suggest that childhood trauma may mark a metabolically burdened subgroup of women with fibromyalgia. Replication in larger samples is required.

**Summary:** In women with fibromyalgia, childhood trauma severity was associated with central adiposity and insulin resistance, independently of adult lifestyle, suggesting a metabolically burdened subgroup.

## Introduction

Fibromyalgia is a chronic primary pain condition characterized by persistent widespread pain, fatigue, sleep disturbance, and emotional distress that cannot be fully explained by an identifiable underlying disease ^5,43^. Fibromyalgia lacks objective diagnostic markers and responds poorly to available treatments ^13,31^.

Multisystem physiological dysregulation involving neuroendocrine, immune, and metabolic systems has been reported in fibromyalgia, including elevated inflammatory markers ^23,26,57^, and stress-system regulation^56^, and adverse metabolic profiles ^45^. However, findings have been inconsistent across studies, and the substantial interindividual variability observed has limited their clinical utility^7,37^. One possible explanation is that biomarker abnormalities are not uniformly distributed but are concentrated in subgroups of patients that current diagnostic criteria do not differentiate.

Psychological trauma is one factor that has been associated with an increased prevalence of functional somatic syndromes including fibromyalgia ^1^, and posttraumatic stress symptoms are also elevated in persons with fibromyalgia ^30,52^. While traumatic events refer to severe, threat-related experiences involving actual or perceived harm, adverse life experiences encompass a broader range of stressful circumstances. These constructs are not fully separable, particularly when exposure to adverse life events occurs in childhood, while the capacity for emotional regulation is still developing ^54^. Childhood exposure to adverse life events has been linked to increased risk of chronic pain in adulthood, with evidence of a dose-dependent relationship ^11,28,35^ and to lifelong health consequences ^10^. Biological embedding has been proposed as the mechanism: repeated or sustained stress including through childhood maltreatment is thought to produce cumulative dysregulation across metabolic, inflammatory, and neuroendocrine systems, a process conceptualized as allostatic load ^15,41,55^. Adiposity, and central adiposity in particular, is a clinically accessible index of this burden and is associated with childhood maltreatment ^16,17,46,47^. Modifiable adult lifestyle factors that may sustain or mitigate this burden include physical activity, nutrition, and psychological health.

Adverse experiences may also alter how the nervous system processes pain. Predictive processing accounts hold that pain arises from the integration of incoming nociceptive input with prior expectation, and that the discrepancy between the two, the prediction error, determines how the experience is updated. ^25,51^. Persistent overweighting of nociceptive input relative to expectation provides a candidate index of maladaptive pain processing that is measurable at the behavioral level ^38,58^. Recent work suggests that chronic pain severity and related symptoms are linked with abnormalities in the integration of expectation and nociceptive input quantifiable as altered expectation-based pain modulation ^3,58,61^. Whether such processing differences are influenced by the physiological burden associated with early adversity has not been established, and their relation to symptom severity in fibromyalgia remains unclear.

The primary aim of this study was to test whether childhood trauma severity is associated with central adiposity and insulin resistance in women with fibromyalgia. We hypothesized that higher Childhood Trauma Questionnaire scores would be associated with larger waist circumference and body mass index and with higher fasting insulin and insulin resistance, and that these associations would not be accounted for by adult lifestyle. Secondary analyses, which we regard as exploratory, examined whether trauma exposure was related to inflammatory, neuroendocrine, and haematological markers; whether trauma-exposed patients could be distinguished from unexposed patients on these measures; how women with fibromyalgia differed from healthy women in lifestyle and in responses on a cued heat pain task; and how trauma exposure, metabolic measures, lifestyle, and prediction error responses related to symptom severity measured with the Fibromyalgia Impact Questionnaire.

## Methods

### Participants and study procedures

50 patients with fibromyalgia diagnosis and 103 pain-free healthy controls were enrolled. Fibromyalgia was diagnosed according to the American College of Rheumatology (ACR) 2010 criteria. Of the 48 women, 25 had fibromyalgia alone and 23 had comorbid chronic back pain. For comparisons between patients and controls, controls were selected from the recruited pool so that the two groups were comparable at the group level rather than by one-to-one pairing: all selected controls were women, and the groups were comparable in mean age (Table 2), yielding 48 patients and 22 controls. Participant numbers for each analysis are shown in Table 1. Numbers completing each component of the protocol are shown in Table 1.

**Table 1.** Participant flow.

| **TIER 1 \| RECRUITED POOL** |  |
|---|---|
| **Patients recruited**<br>n = 50 (48 women, 2 men)<br>27 fibromyalgia alone<br>23 fibromyalgia with comorbid chronic back pain | **Pain-free controls recruited**<br>n = 103 (63 women, 39 men) |
| ↓ | ↓ |
| **Assessments completed, patients**<br>Schema Task n = 48<br>Pain threshold and tolerance n = 49<br>Lifestyle questionnaire n = 48<br>BTQ n = 48 CTQ n = 38 ACE n = 24<br>STAI n = 47 BDI n = 48 PCS n = 48<br>FIQ n = 30<br>Fasting blood sampling n = 31 | **Assessments completed, controls**<br>Schema Task n = 61<br>Pain threshold n = 95 tolerance n = 94<br>Lifestyle questionnaire n = 35<br>STAI n = 98 BDI n = 98 PCS n = 99<br>No fasting blood sampling |
| **TIER 2 \| ANALYSED SAMPLES** |  |
| **Patient versus control comparisons**<br>Women selected from the recruited pool so that the groups were comparable in mean age<br>Patients n = 48 Controls n = 22<br>Demographic, psychological, lifestyle, and pain-related measures (Tables 2, 4, 5) |  |
| ↓ |  |
| **Within-patient associations**<br>Patients with fasting biomarker data, women only n = 30<br>With childhood trauma, symptom severity, lifestyle, or Schema Task data n = 29 to 30<br>Adverse Childhood Experiences subset n = 13 |  |

*Participants entered the study in two tiers. Tier 1 is the recruited pool: 50 patients with fibromyalgia, 27 with fibromyalgia alone and 23 with comorbid chronic back pain, and 103 pain-free controls. Assessment totals give the number of participants in the pool with valid data for each measure, and fasting blood sampling was performed in patients only. Tier 2 comprises the samples entering each analysis. For patient versus control comparisons, controls were selected from the recruited pool to match the patient group at the group level rather than by one-to-one pairing: all selected controls were women, and the two groups were comparable in mean age (Table 2), yielding 48 patients and 22 controls. Within-patient analyses used the patients with fasting biomarker data, restricted to women, and were further reduced where a test required additional measures. Numbers in Tier 2 give the participants selected into each analysis. Per-measure sample sizes reported in Tables 2, 4, and 5 are lower where data were missing for individual measures.*
*Abbreviations: ACE, Adverse Childhood Experiences; BDI, Beck Depression Inventory; BTQ, Brief Trauma Questionnaire; CTQ, Childhood Trauma Questionnaire; FIQ, Fibromyalgia Impact Questionnaire; PCS, Pain Catastrophizing Scale; STAI, State-Trait Anxiety Inventory.*

**Table 2.** Demographic and clinical characteristics of fibromyalgia patients and healthy controls.

| **Measure** | **Fibromyalgia** | **Healthy controls** | **Statistic** | **p** |
|---|---|---|---|---|
| Age (years) | 42.19 ± 11.73 (42) | 42.60 ± 16.66 (25) | U = 351.50 | .55 |
| State anxiety (STAI) | 48.55 ± 10.02 (40) | 40.67 ± 7.46 (21) | t = 3.17 | .002* |
| Trait anxiety (STAI) | 49.03 ± 12.32 (40) | 37.52 ± 9.46 (21) | t = 3.73 | <.001* |
| Depression (BDI) | 22.73 ± 10.18 (40) | 9.73 ± 7.07 (22) | U = 753.00 | <.001* |
| Pain catastrophizing (PCS) | 24.58 ± 11.82 (40) | 13.27 ± 7.04 (22) | t = 4.72 | <.001* |
| Brief Pain Inventory severity | 55.34 ± 15.76 (41) | — | — | — |
| FIQ total | 64.30 ± 10.78 (36) | — | — | — |
| FM diagnostic criteria total | 9.93 ± 3.02 (42) | — | — | — |
| Widespread Pain Index total | 13.00 ± 4.54 (42) | — | — | — |

*Values are mean ± SD (n). Group differences were tested with independent-samples t tests (t) or Mann-Whitney U tests (U). Asterisks denote p < .05. Abbreviations: BDI, Beck Depression Inventory; FIQ, Fibromyalgia Impact Questionnaire; FM, fibromyalgia; PCS, Pain Catastrophizing Scale; STAI, State-Trait Anxiety Inventory.*

Participants were recruited through the Queen Elizabeth II Health Sciences Centre chronic pain clinic and through community advertisement in Halifax, Nova Scotia, Canada. Inclusion criteria for fibromyalgia participants were a physician diagnosis of fibromyalgia, verified from clinic records for participants recruited through the pain clinic and by self-report for those recruited through community advertisement with a written record, together with fulfilment of the ACR 2010 criteria assessed at study entry, age between 18 and 75 years, and the ability to read and respond in English. Exclusion criteria were neurological conditions affecting pain processing, severe psychiatric illness, substance use disorder, current opioid therapy, and contraindications to experimental heat pain procedures. Control participants were age-matched women with no chronic pain condition, no psychiatric diagnosis, and no regular pain medication use. Analyses were restricted to women. Fibromyalgia is diagnosed far more often in women than in men, and only two men were recruited, too few to support sex-stratified analysis, the two male participants would have introduced variance that the sample could not resolve, so they were excluded from all analyses.

The study (ClinicalTrials.gov NCT02991625) was approved by the Nova Scotia Health Research Ethics Board (Romeo File No. 1021846), and all participants provided written informed consent prior to participation. Trauma history, trauma symptoms, and affective and pain outcomes were assessed using a battery of validated self-report questionnaires administered electronically through REDCap, ensuring standardised presentation and secure data capture.

No analyses were pre-registered. The primary analysis was restricted to the association between childhood trauma severity and four pre-defined metabolic outcomes. All other analyses are reported as secondary and exploratory; they identify associations that require confirmation in an independent sample.

### Anthropometric and blood-based measures

Height, weight, waist circumference, and hip circumference were measured by a trained assessor. Body mass index (BMI) was calculated as weight in kilograms divided by height in metres squared, and the waist-to-hip ratio as waist divided by hip circumference.

Fasting blood samples were collected from fibromyalgia participants between 7:00 am and 9:00 am. Assayed measures were fasting glucose, insulin, high-sensitivity C-reactive protein (hsCRP), cortisol, thyroid-stimulating hormone (TSH), white blood cell count (WBC), red blood cell count (RBC), hemoglobin, and hematocrit. These measures were selected to index the physiological systems implicated in allostatic load and to be obtainable from a routine clinical panel. Fasting glucose and insulin, from which insulin resistance was derived, index metabolic regulation; hsCRP is a marker of systemic inflammation; cortisol indexes hypothalamic-pituitary-adrenal function; TSH indexes thyroid function, which is routinely screened in fibromyalgia because hypothyroidism can mimic its symptoms; and white blood cell count, red blood cell count, hemoglobin, and hematocrit provide immune and haematological indices. All assays were performed by the clinical laboratory at Nova Scotia Health, Halifax, Nova Scotia, using its standard clinical procedures, and individual biomarkers were classified as elevated or reduced relative to the reference intervals reported by that laboratory. Insulin resistance was quantified using the Homeostatic Model Assessment of Insulin Resistance (HOMA-IR), calculated as fasting glucose (mmol/L) multiplied by fasting insulin (mU/L) divided by 22.5, with insulin converted from the pmol/L values reported by the laboratory. HOMA-IR values of 1.8 or 2.0 and above have been proposed as indicating insulin resistance, based on the level at which risk for metabolic syndrome rises ^21,27,36,40^; we adopted the lower cut-off, defining insulin resistance as HOMA-IR at or above 1.8.

### Clinical and psychosocial assessment

Medication use, clinical history, and secondary chronic pain conditions were recorded for all participants. Fibromyalgia severity was assessed with the ACR 2010 diagnostic criteria, which comprise the Widespread Pain Index (the number of 19 body regions in which pain was present in the preceding week, range 0 to 19) and the Symptom Severity Scale (fatigue, waking unrefreshed, cognitive symptoms, and the extent of somatic symptoms, range 0 to 12); criteria are met when the Widespread Pain Index is 7 or above and the Symptom Severity Scale is 5 or above, or the Widespread Pain Index is 3 to 6 and the Symptom Severity Scale is 9 or above, with symptoms present at a similar level for at least three months, and the Fibromyalgia Impact Questionnaire (FIQ). Anxiety was assessed with the State-Trait Anxiety Inventory (STAI), depression with the Beck Depression Inventory (BDI), and pain catastrophizing with the Pain Catastrophizing Scale (PCS).

### Trauma exposure

Lifespan trauma exposure was assessed with the Brief Trauma Questionnaire (BTQ)^50^. Developmental trauma, defined here as exposure to childhood maltreatment or adversity, was assessed with the short form of the Childhood Trauma Questionnaire (CTQ) ^9^and the Adverse Childhood Experiences (ACE) questionnaire^22^.

The BTQ is a 10-item measure of exposure to traumatic events across the lifespan involving life threat or serious injury (Criterion A). Items are scored on a binary scale, and the BTQ total is the number of items endorsed (range 0 to 10). Lifespan trauma exposure was defined as endorsement of at least one item.

The CTQ is a 28-item questionnaire assessing severity of exposure across five domains of childhood maltreatment occurring before age 18: emotional abuse, physical abuse, sexual abuse, emotional neglect, and physical neglect, each rated on a five-point scale (1 = never true; 5 = very often true). Two CTQ variables were derived. The CTQ total score is the sum of item responses across all five domains and was used as a continuous index of childhood trauma severity in all correlation analyses. In addition, each domain was dichotomised at the moderate-to-severe cut-offs from the CTQ manual (13 or above for emotional abuse, 10 or above for physical abuse, 8 or above for sexual abuse, 15 or above for emotional neglect, and 10 or above for physical neglect^9^; to indicate the presence or absence of exposure in that domain. Childhood trauma exposure status, used as the binary classification variable in the receiver operating characteristic analyses, was defined as endorsement of at least one domain at this level, following the convention applied in previous fibromyalgia and stress-endocrinology studies ^14,32^. These thresholds were chosen over the lower bands because the latter classify the majority of community samples as exposed and so provide less separation between groups.

The ACE questionnaire is a 10-item measure of adverse experiences before age 18, scored on a binary scale. The ACE total is the number of items endorsed (range 0 to 10), and exposure was defined as endorsement of at least one item. The ACE questionnaire was added to the protocol after data collection had begun and was completed by 13 fibromyalgia patients, so ACE analyses are reported as exploratory and were not corrected for multiple comparisons.

### Lifestyle assessment

Health behaviours and attitudes were assessed using the Lifestyle and Habits Questionnaire, Brief version (LHQ-B^19^), a self-report measure administered electronically through REDCap. The LHQ-B yields scores in eight domains: health and exercise, psychological health, substance use, nutrition, environmental concern, social concern, accident prevention, and sense of purpose. A total lifestyle score was calculated as the sum of the eight domain scores. Higher scores indicate healthier lifestyle behaviours and attitudes at both the domain and total level. The measure has demonstrated acceptable to excellent internal consistency across domains, with Cronbach alpha values ranging from .65 to .91.

### Pain assessments

Pain threshold, defined as the minimum intensity at which pain is first perceived, and pain tolerance, defined as the maximum intensity an individual is willing to endure, were assessed by thermal stimulation using a 30 by 30 mm contact thermode (Medoc TSA-II Advanced Thermosensory Stimulator or Medoc QST TCS-II; Medoc, Ramat Yishai, Israel) applied to the left tibialis anterior. In each condition participants received three consecutive stimulus presentation trials beginning at 35 °C and increasing at 1 °C per second, while holding a button that terminated the stimulus immediately when pressed. For pain threshold, participants were instructed to press when the stimulus first became painful; for pain tolerance, when the pain could no longer be tolerated. The three trial termination temperatures were averaged to derive each measure.

Schema Task stimuli were delivered to the left lower leg using a contact thermode (QST.Lab, Strasbourg, France), with stimulus temperatures ranging from 43.5 to 47.0 °C and pain ratings collected on a 0 to 100 numerical rating scale.

In the Schema Task, a visual cue indicating the intensity of the upcoming stimulus preceded each noxious heat stimulus. Cue and stimulus were either matched, with the cued intensity equal to the delivered intensity, or mismatched, creating a prediction error. Two mismatched conditions were used: a high prediction error condition with a 47 °C stimulus and a low prediction error condition with a 45 °C stimulus, the former producing a larger discrepancy between cued and delivered intensity. Bottom-up prediction error was derived from trials on which cues were identical but stimulus intensities differed, and top-down threat bias from trials on which cues differed but stimulus intensity was the same. Peak values of each index refer to the point of maximum prediction error.

## Statistical analysis

Analyses were organised in two tiers. The primary analysis tested whether childhood trauma severity (CTQ total) was associated with four metabolic outcomes: waist circumference, body mass index, fasting insulin, and log-transformed HOMA-IR. These four correlations formed a single family for Benjamini-Hochberg correction, and the primary result was then re-examined with the lifestyle total score partialled out. All remaining analyses were secondary and exploratory: comparisons between patients and controls on psychological, lifestyle, and pain measures; associations between trauma exposure and the non-metabolic biomarkers; classification of trauma-exposed and unexposed patients; correlates of symptom severity; partial correlations among trauma, metabolic burden, lifestyle, and prediction error responses; and sensitivity analyses for medication, age, and comorbid back pain. These are reported with the correction family stated for each, and their results should be read as hypothesis-generating. With 29 participants, the primary analysis had 80% power to detect a correlation of 0.51 or larger at two-tailed alpha 0.05. Distributions were assessed for normality using the Shapiro-Wilk test and inspection of histograms and Q-Q plots. Group differences were tested with independent-samples t tests for normally distributed variables and Mann-Whitney U tests otherwise. Schema Task pain ratings were analysed with two-way analyses of variance testing the main effect of group across the full cue intensity range, with Bonferroni-corrected post-hoc comparisons at each cue intensity level.

Associations among trauma exposure, biomarkers, lifestyle, and pain measures were quantified with Pearson correlations, or Spearman correlations where distributional assumptions were not met. HOMA-IR was log-transformed to correct positive skew wherever treated as a continuous variable. Effect sizes are reported as correlation coefficients with 95% confidence intervals derived by Fisher z transformation. Benjamini-Hochberg false discovery rate ^8^correction was applied at q < 0.10 within each family of tests, and the family is stated for each analysis.

Receiver operating characteristic analyses used childhood trauma exposure status as the classification variable, with areas under the curve and 95% confidence intervals estimated under the nonparametric assumption.

To examine how trauma exposure, metabolic burden, lifestyle, and prediction error responses related to symptom severity, partial correlations were computed in patients with complete biomarker and Schema Task data. These analyses were specified after the primary analysis, are exploratory, and are reported without correction. Partial correlations are descriptive rather than estimates of mediation, and the cross-sectional design does not permit inference about temporal ordering. Analyses were conducted in SPSS [IBM].

## Results

### Group differences in demographic and psychological measures

Fibromyalgia patients and healthy controls did not differ significantly in age (FM 42.19 ± 11.73 years; HC 42.60 ± 16.66 years; U(65) = 351.50, p = 0.55). Patients showed significantly higher state anxiety (t(59) = 3.17, p = 0.002), trait anxiety (t(59) = 3.73, p < 0.001), depression (U(60) = 753.00, p < 0.001), and pain catastrophizing (t(60) = 4.72, p < 0.001) than controls (Table 2).

### Biomarker abnormalities and variability in fibromyalgia

Biomarker profiles in the fibromyalgia sample showed widespread abnormalities (Table 3). Among the 30 patients with fasting blood data, 70% had elevated BMI (30.99 ± 7.77 kg/m²), 63% met criteria for insulin resistance (HOMA-IR 2.98 ± 2.41), and 40% had elevated hsCRP (4.11 ± 5.60 mg/L). Abnormalities were therefore common but were not distributed evenly across the sample.

**Table 3.** Blood-based biomarker characteristics in fibromyalgia patients.

| **Measure** | **Mean ± SD (n)** | **Units** | **Lower limit** | **Upper limit** | **Below range n (%)** | **Above range n (%)** |
|---|---|---|---|---|---|---|
| BMI | 30.99 ± 7.77 (30) | kg/m<sup>2</sup> | 18.5 | 25.0 | 1 (3) | 21 (70) |
| Cortisol | 303.70 ± 132.70 (30) | nmol/L | 140 | 635 | 2 (7) | 0 (0) |
| HOMA-IR | 2.98 ± 2.41 (30) | index | n/a | 1.8 | — | 19 (63) |
| Insulin | 86.90 ± 58.90 (30) | pmol/L | 15 | 80 | 0 (0) | 12 (40) |
| hsCRP | 4.11 ± 5.60 (30) | mg/L | n/a | 3.0 | — | 12 (40) |
| WBC | 6.98 ± 1.89 (30) | ×10<sup>9</sup>/L | 4.0 | 11.0 | 1 (3) | 1 (3) |
| RBC | 4.53 ± 0.35 (30) | ×10<sup>12</sup>/L | 4.0 | 5.2 | 1 (3) | 1 (3) |
| TSH | 2.30 ± 1.23 (28) | mIU/L | 0.4 | 4.0 | 0 (0) | 2 (7) |

*Reference limits are established clinical ranges. Columns 6 and 7 give the number and percentage of patients falling below and above those limits. Abbreviations: BMI, body mass index; HOMA-IR, Homeostatic Model Assessment of Insulin Resistance; hsCRP, high-sensitivity C-reactive protein; RBC, red blood cell count; TSH, thyroid-stimulating hormone; WBC, white blood cell count.*

### Primary analysis: childhood trauma and metabolic measures

In the primary analysis, childhood trauma severity (CTQ total) was associated with each of the four pre-defined metabolic outcomes in the 29 women with both CTQ and biomarker data: waist circumference (r = 0.70, 95% CI 0.45 to 0.85, p < 0.001), body mass index (r = 0.65, 95% CI 0.37 to 0.82, p < 0.001), fasting insulin (r = 0.63, 95% CI 0.34 to 0.81, p < 0.001), and insulin resistance (log HOMA-IR, r = 0.60, 95% CI 0.30 to 0.79, p = 0.001). All four associations survived Benjamini-Hochberg correction within the primary family. The associations were largely unchanged after adjustment for adult lifestyle: with the lifestyle total score partialled out, the association between CTQ total and insulin resistance was partial r = 0.55 (95% CI 0.22 to 0.76, p = 0.003), and with the health and exercise subscale partialled out it was partial r = 0.55 (95% CI 0.22 to 0.77, p = 0.002).

Secondary correlations among trauma exposure, BMI, and the remaining biomarkers are shown in Figure 2. Childhood trauma was also associated with WBC (r = 0.43, p = 0.019) but not with hsCRP (r = 0.14, p = 0.470). BMI correlated with fasting insulin (r = 0.59, p = 0.001), HOMA-IR (r = 0.56, p = 0.001), hsCRP (r = 0.46, p = 0.010), and WBC (r = 0.37, p = 0.043). Lifespan trauma (BTQ total) was associated with higher TSH (r = 0.51, p = 0.006) and lower RBC (r =-0.43, p = 0.021). These secondary correlations are exploratory and should be interpreted with caution given the number of tests relative to the sample size.

**Figure 1.**
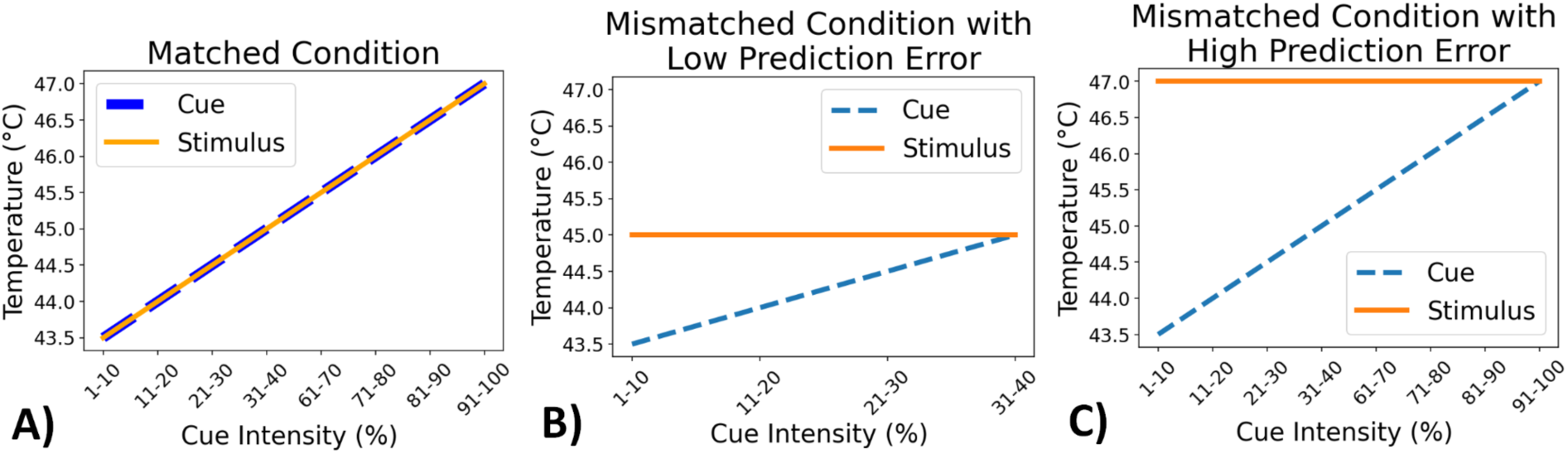
Schema Task. (A) Matched condition, in which the cued and delivered intensities correspond. (B) Mismatched condition with low prediction error, maximum stimulus intensity 45 °C. (C) Mismatched condition with high prediction error, maximum stimulus intensity 47 °C, in which the discrepancy between cue and stimulus is larger.

**Figure 2.**
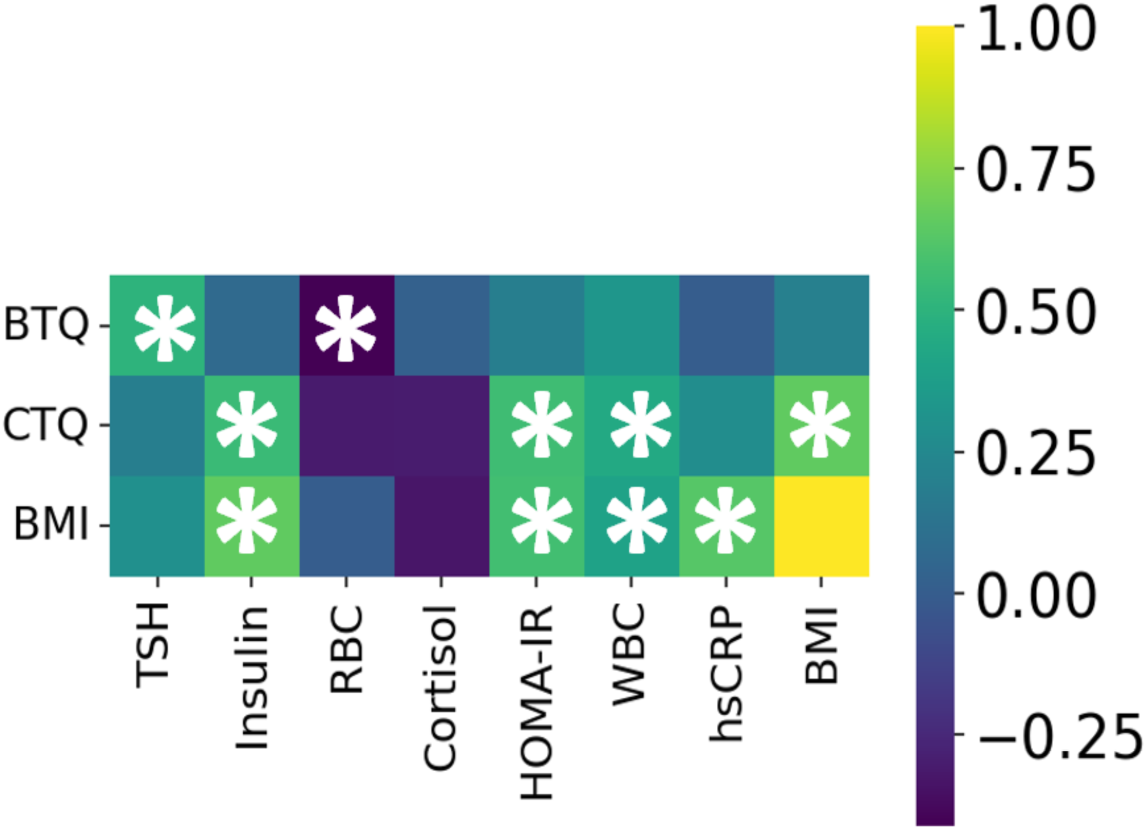
Correlations between blood-based measures, trauma exposure, and BMI in fibromyalgia. Asterisks indicate statistically significant correlations. Abbreviations: BMI, body mass index; HOMA-IR, Homeostatic Model Assessment of Insulin Resistance; hsCRP, high-sensitivity C-reactive protein; RBC, red blood cell count; TSH, thyroid-stimulating hormone; WBC, white blood cell count.

### Secondary and exploratory analyses

All analyses in the following sections are secondary and exploratory. They involve a larger number of comparisons in a small sample, and the estimates should be regarded as hypothesis-generating.

### Pain and prediction error responses

Fibromyalgia patients and healthy controls did not differ in pain threshold (t(59) =-1.41, p = 0.16) or pain tolerance (t(58) =-0.56, p = 0.58; Table 4). Peak bottom-up prediction error and peak top-down threat bias also did not differ between groups (U(57) = 437.5, p = 0.35; t(57) = 0.18, p = 0.86). Mean bottom-up prediction error was higher in the fibromyalgia group (t(57) = 2.07, p = 0.04), although this did not survive correction within the table (q = 0.110).

**Table 4.**
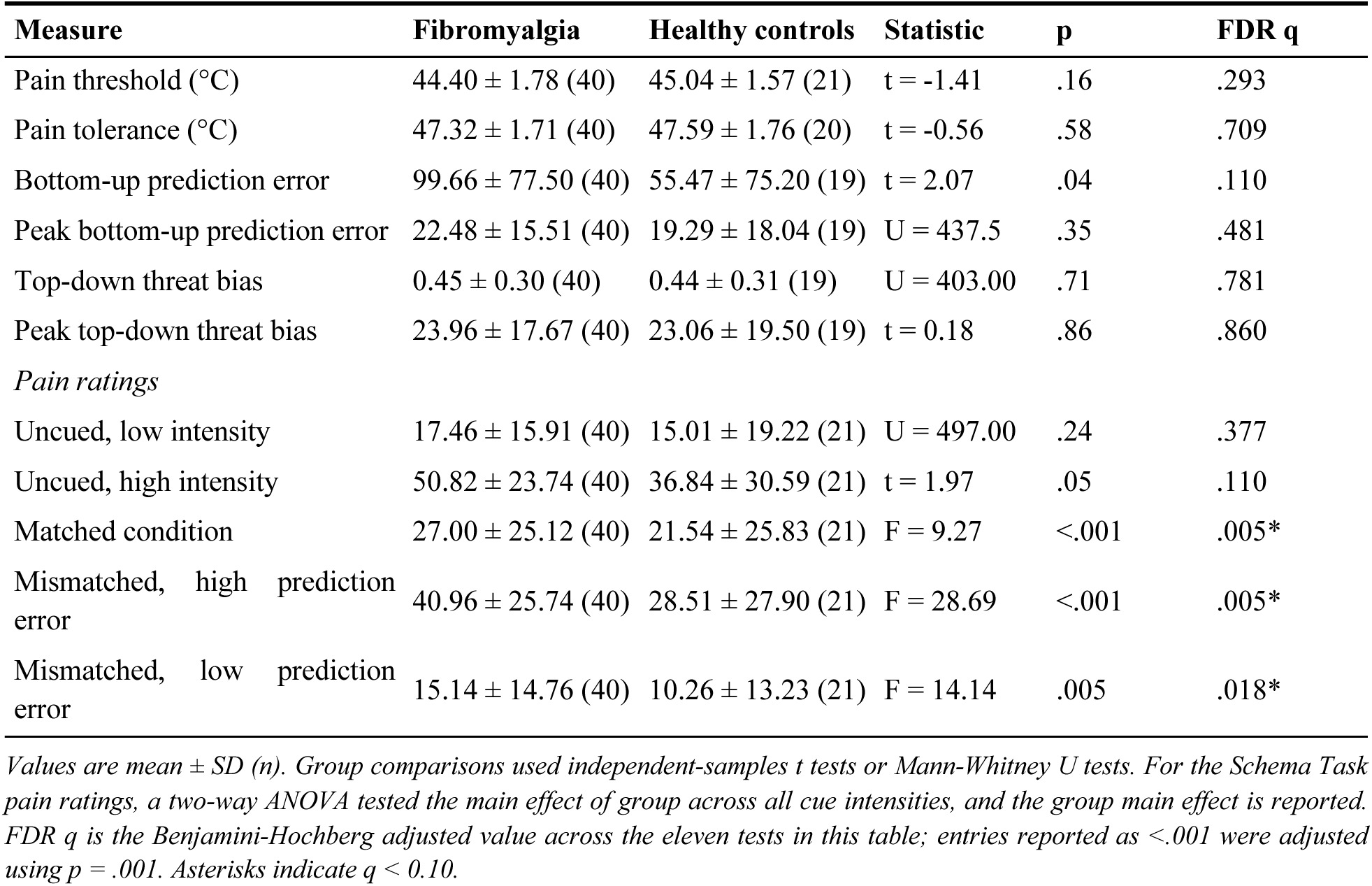
Pain-related behavioural measures in fibromyalgia patients and healthy controls.

A two-way ANOVA testing the effect of group across the full cue intensity range found a significant main effect of group in all three Schema Task conditions (Table 4), with patients reporting greater pain than controls (Figure 3). Bonferroni-corrected post-hoc tests localised these differences to the mismatched conditions. In the mismatched condition with low prediction error, patients and controls differed at the 31 to 40 cue intensity level (U(59) = 586, p = 0.01). In the mismatched condition with high prediction error, they differed at the 21 to 30 (U(59) = 583, p = 0.04), 31 to 40 (U(59) = 564.5, p = 0.01), and 61 to 70 (U(59) = 540.5, p = 0.03) levels. Post-hoc differences at individual cue intensity levels were therefore confined to the mismatched conditions, although a main effect of group was present in all three conditions, so a general elevation in pain ratings cannot be excluded.

**Figure 3.**
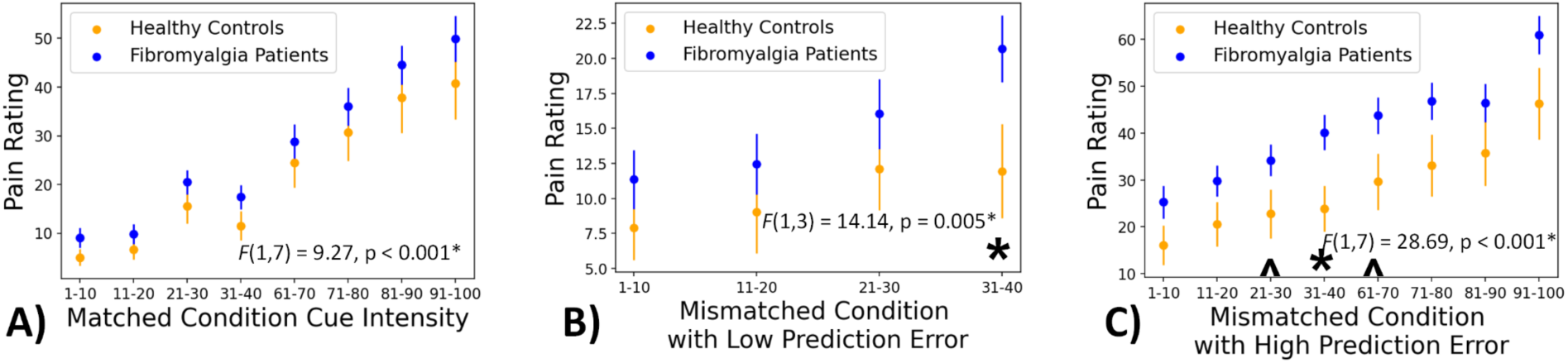
Group differences in Schema Task pain ratings. Circles represent means and vertical lines the standard error of the mean. A two-way ANOVA showed a significant main effect of group in all three conditions. Asterisks indicate differences significant after Bonferroni post-hoc correction; carets indicate differences significant before but not after correction.

### Group differences and associations for lifestyle

Fibromyalgia patients scored lower than healthy controls on lifestyle total (t(60) =-4.45, p < 0.001), health and exercise (t(60) =-5.30, p < 0.001), and psychological health (t(60) =-7.18, p < 0.001; Table 5). The remaining subscales did not differ between groups.

**Table 5.**
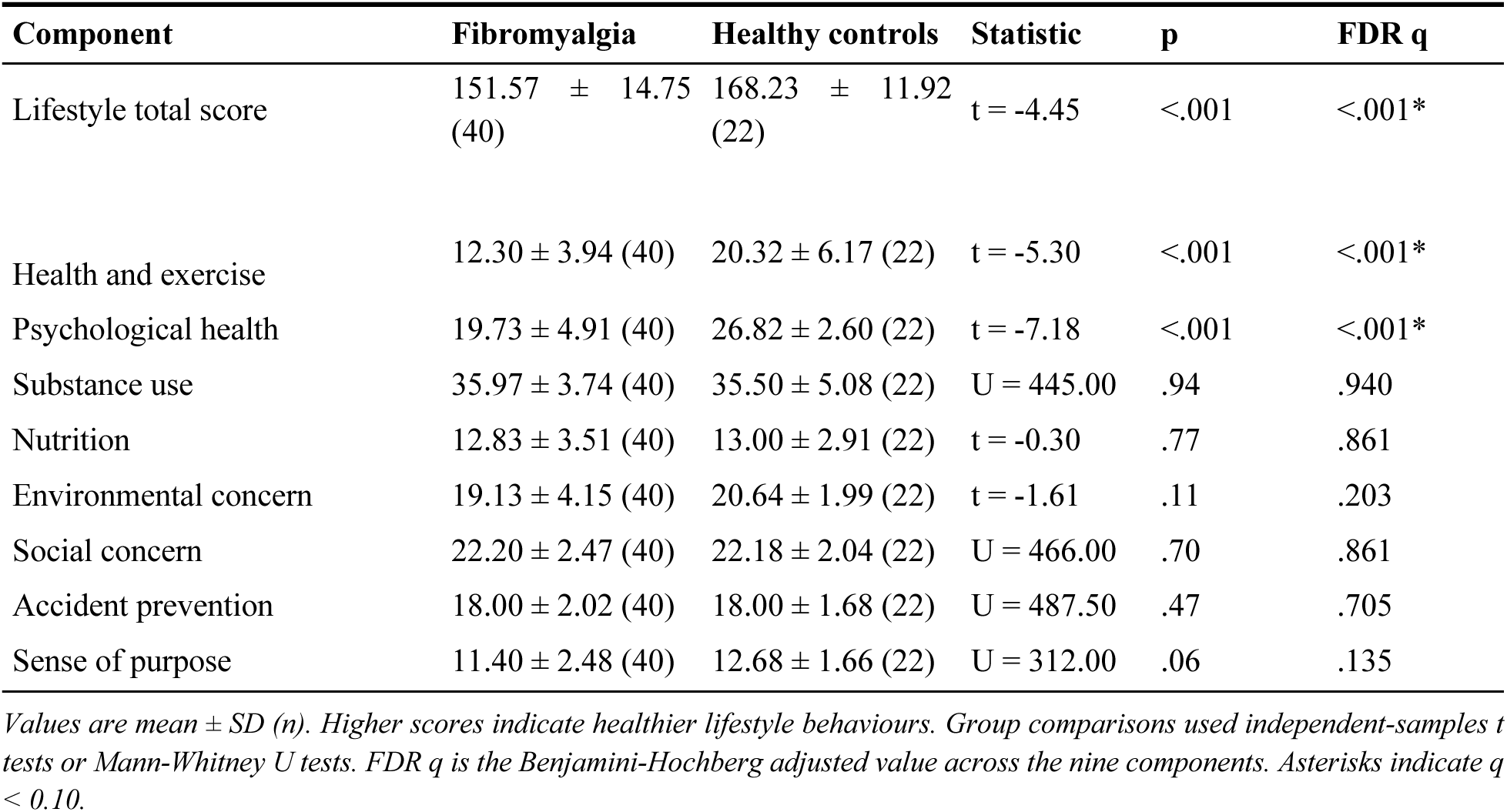
Lifestyle and Habits Questionnaire component scores in fibromyalgia patients and healthy controls.

| **Component** | **Fibromyalgia** | **Healthy controls** | **Statistic** | **p** | **FDR q** |
|---|---|---|---|---|---|
| Lifestyle total score | 151.57 ± 14.75 (40) | 168.23 ± 11.92 (22) | t = -4.45 | <.001 | <.001* |
| Health and exercise | 12.30 ± 3.94 (40) | 20.32 ± 6.17 (22) | t = -5.30 | <.001 | <.001* |
| Psychological health | 19.73 ± 4.91 (40) | 26.82 ± 2.60 (22) | t = -7.18 | <.001 | <.001* |
| Substance use | 35.97 ± 3.74 (40) | 35.50 ± 5.08 (22) | U = 445.00 | .94 | .940 |
| Nutrition | 12.83 ± 3.51 (40) | 13.00 ± 2.91 (22) | t = -0.30 | .77 | .861 |
| Environmental concern | 19.13 ± 4.15 (40) | 20.64 ± 1.99 (22) | t = -1.61 | .11 | .203 |
| Social concern | 22.20 ± 2.47 (40) | 22.18 ± 2.04 (22) | U = 466.00 | .70 | .861 |
| Accident prevention | 18.00 ± 2.02 (40) | 18.00 ± 1.68 (22) | U = 487.50 | .47 | .705 |
| Sense of purpose | 11.40 ± 2.48 (40) | 12.68 ± 1.66 (22) | U = 312.00 | .06 | .135 |

*Values are mean ± SD (n). Higher scores indicate healthier lifestyle behaviours. Group comparisons used independent-samples t tests or Mann-Whitney U tests. FDR q is the Benjamini-Hochberg adjusted value across the nine components. Asterisks indicate q < 0.10.*

Within the fibromyalgia sample, lower lifestyle total scores (higher scores indicate healthier behaviours and attitudes) were associated with greater trauma exposure and with larger waist circumference and body mass index, but not with FIQ total or with pain-processing measures (Figure 4). Lower lifestyle total scores were associated with lifespan trauma exposure (BTQ, r =-0.57, 95% CI-0.78 to-0.26, p = 0.001, q = 0.014) and with childhood trauma (CTQ total, r =-0.49, 95% CI-0.72 to-0.15, p = 0.006, q = 0.027). Lower lifestyle total scores were also associated with increased waist circumference (r =-0.50, 95% CI-0.73 to-0.17, p = 0.005, q = 0.027) and body mass index (r =-0.46, 95% CI-0.70 to-0.12, p = 0.011, q = 0.028), but with decreased cortisol (r = 0.46, 95% CI 0.12 to 0.70, p = 0.011, q = 0.028). All five associations survived Benjamini-Hochberg correction across the 13 tests at q < 0.10.

**Figure 4.**
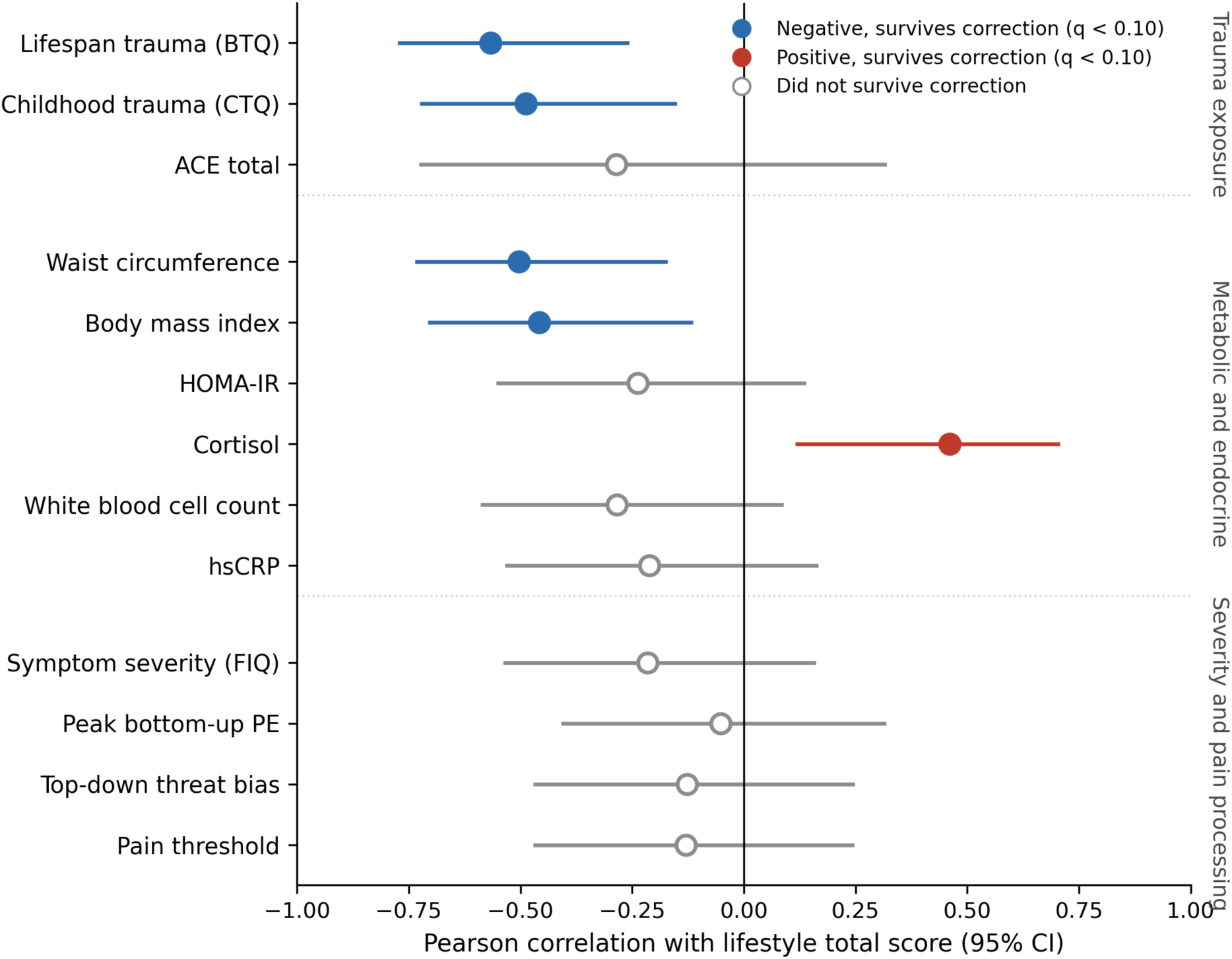
Associations between lifestyle and trauma, metabolic, and pain measures in fibromyalgia. Pearson correlations between the Lifestyle and Habits Questionnaire total score and measures of trauma exposure, metabolic and endocrine function, and symptom severity and pain processing (n = 30, except ACE total, n = 13). Higher lifestyle scores indicate healthier behaviours, so negative coefficients denote poorer lifestyle in association with higher values of the outcome. Points show the correlation coefficient and horizontal lines the 95% confidence interval. Coloured filled points mark associations surviving Benjamini-Hochberg correction at q < 0.10 across the 13 tests shown, with blue indicating negative and red positive associations; grey open points did not survive correction. Abbreviations: ACE, Adverse Childhood Experiences; BTQ, Brief Trauma Questionnaire; CTQ, Childhood Trauma Questionnaire; FIQ, Fibromyalgia Impact Questionnaire; HOMA-IR, Homeostatic Model Assessment of Insulin Resistance; PE, prediction error; TD, top-down; WBC, white blood cell count.

Associations of the lifestyle total scores with the remaining metabolic and inflammatory markers were in the expected direction but did not reach significance: insulin resistance (log HOMA-IR, r =-0.30, 95% CI-0.60 to 0.07, p = 0.110), white blood cell count (r =-0.28, p = 0.140), and log hsCRP (r =-0.25, p = 0.196). In the reduced subset with ACE data (n = 13) the lifestyle total score was not associated with the ACE total score (r =-0.29, p = 0.345). Lifestyle total scores were also unrelated to symptom severity (FIQ total, r =-0.22, 95% CI-0.54 to 0.16, p = 0.255) and to pain processing, including peak bottom-up prediction error (r =-0.05, p = 0.797), top-down threat bias (r =-0.12, p = 0.525), and pain threshold (r =-0.12, p = 0.529).

Non-significant associations should be interpreted as inconclusive rather than as evidence of no association, and the confidence intervals reported throughout should be given more weight than the point estimates.

### Exploratory correlates of fibromyalgia symptom severity

In an exploratory analysis, we examined which trauma, pain-processing, metabolic, and lifestyle measures were associated with fibromyalgia symptom severity (FIQ total), using Pearson correlations with Benjamini-Hochberg FDR correction applied across the 22 predictors at q < 0.10 (Figure 5).

**Figure 5.**
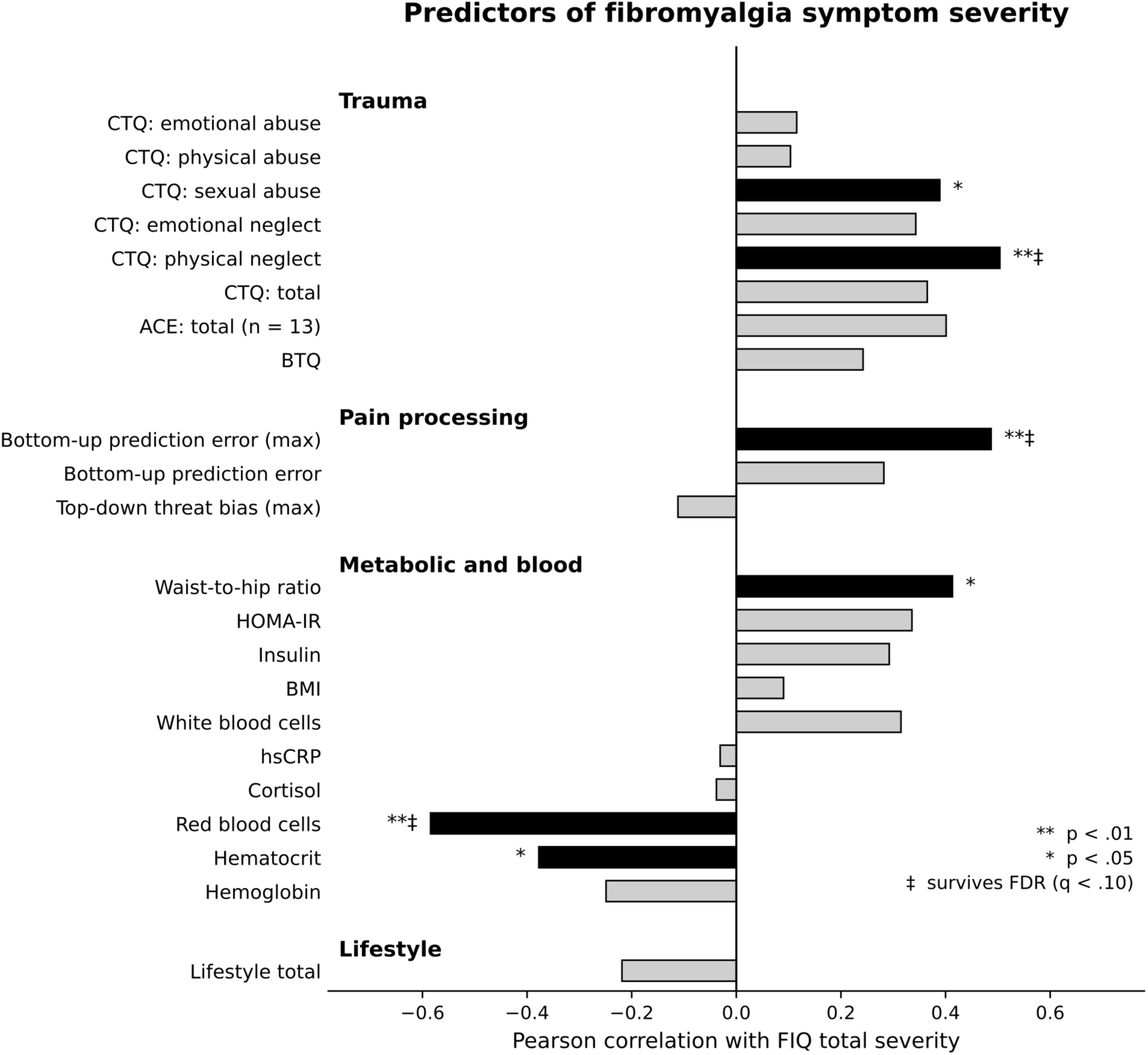
Exploratory correlates of fibromyalgia symptom severity. Pearson correlations between symptom severity (FIQ total) and trauma, pain-processing, metabolic and blood, and lifestyle measures (n = 29, except ACE total, n = 13). Bar length indicates the correlation coefficient and bar direction its sign, with positive values reflecting associations with greater severity. Among trauma measures, childhood physical neglect (r = 0.50) and sexual abuse (r = 0.39) were associated with greater severity, whereas the remaining childhood maltreatment subscales and lifespan trauma (BTQ) were not. Among pain-processing measures, peak bottom-up prediction error was associated with severity (r = 0.49), whereas mean bottom-up prediction error and top-down threat bias were not. Among metabolic and blood measures, red blood cell count (r = - 0.58), waist-to-hip ratio (r = 0.41), and hematocrit (r =-0.38) were associated with severity, whereas BMI was not (r = 0.1). Total lifestyle score was unrelated. Filled bars and asterisks indicate uncorrected significance (** p <.01, * p <.05, two-tailed). The double dagger (‡) marks associations surviving Benjamini-Hochberg correction at q < 0.10 across the 22 predictors shown: red blood cell count, childhood physical neglect, and peak bottom-up prediction error.

Among trauma measures, FIQ total was associated with CTQ total scores (r = 0.37, p = 0.052) at trend level. Among the five CTQ subscales, FIQ total was associated with physical neglect (r = 0.50, p = 0.005) and sexual abuse (r = 0.39, p = 0.037), and with emotional neglect (r = 0.34, p = 0.068) at trend level. Emotional abuse and physical abuse were not associated with severity, and neither lifespan trauma (BTQ, r = 0.24, p = 0.205) nor ACE total (r = 0.40, p = 0.174) reached significance, though the latter was derived from a reduced subset (n = 13). Only childhood physical neglect survived correction. This pattern is consistent with, but does not establish, a specific contribution of early maltreatment rather than of overall trauma burden.

Among pain-processing measures, peak bottom-up prediction error was associated with FIQ total (r = 0.49, p = 0.007) and survived correction, whereas mean bottom-up prediction error (r = 0.28, p = 0.138) and top-down threat bias (r =-0.11, p = 0.565) were not. In this sample, symptom severity was therefore associated with the magnitude of the response to unexpected noxious input rather than with top-down expectancy.

Among metabolic and blood measures, red blood cell count was negatively associated with FIQ total (r =-0.58, p = 0.001) and was the strongest correlate in the analysis, surviving correction. Waist-to-hip ratio was associated with FIQ total (r = 0.41, p = 0.026) but did not survive correction and neither waist circumference (r = 0.26, p = 0.173) nor BMI (r = 0.10, p = 0.613) was associated with severity. Hematocrit was inversely associated with FIQ total (r =-0.38, p = 0.043) although this did not survive correction. HOMA-IR (r = 0.34, p = 0.075), white blood cell count (r = 0.32, p = 0.096), and fasting insulin (r = 0.29, p = 0.124) all had positive associations with FIQ total that did not reach significance. Cortisol (r =-0.03, p = 0.893) and hsCRP (r =-0.03, p = 0.894) were unrelated to severity. The FIQ total score was unrelated to the Lifestyle and Habits Questionnaire total score (r =-0.22, p = 0.255).

Across all domains, three of the 22 predictors survived correction: red blood cell count (q = 0.019), childhood physical neglect (q = 0.054), and peak bottom-up prediction error (q = 0.054). One marker from each of the trauma, pain-processing, and blood-based domains therefore remained associated with severity after correction. This pattern would be consistent with separate contributions from early adversity, nociceptive processing, and physiological burden, but the number of tests relative to the sample size means that it requires replication.

### Secondary analysis: separation of trauma-exposed and unexposed patients

Of the 30 fibromyalgia patients with CTQ and biomarker data, 17 (57%) endorsed at least one maltreatment domain at the moderate-to-severe cut-off and were classified as trauma-exposed, and 13 (43%) were unexposed. Emotional abuse, emotional neglect, sexual abuse, and physical neglect were each endorsed by 10 to 12 patients and physical abuse by 3. Among the 26 controls with CTQ data, 8 (31%) met the same criterion. Trauma-exposed and unexposed patients did not differ in age (42.2 ± 9.6 versus 42.2 ± 13.1 years, p = 0.996).

Trauma-exposed and unexposed fibromyalgia patients were distinguished most clearly by anthropometric and metabolic measures: waist circumference (AUC .930, 95% CI .836 to 1.000), body mass index (AUC .878, 95% CI .753 to 1.000), hip circumference (AUC .855, 95% CI .719 to .991), fasting insulin (AUC .833, 95% CI .687 to .978), and HOMA-IR (AUC .783, 95% CI .619 to .947). Eight of the seventeen measures survived Benjamini-Hochberg correction at q < 0.10 (Table 6, Figure 6); lifestyle total (AUC .695) and white blood cell count (AUC .692) did so at the margin (q =.099). Symptom severity, prediction error, and the inflammatory, neuroendocrine, and haematological measures did not separate the groups. Because the primary analysis already established the association between childhood trauma and these metabolic measures, this classification analysis is a complementary description of the same relationship rather than independent evidence for it.

**Figure 6.**
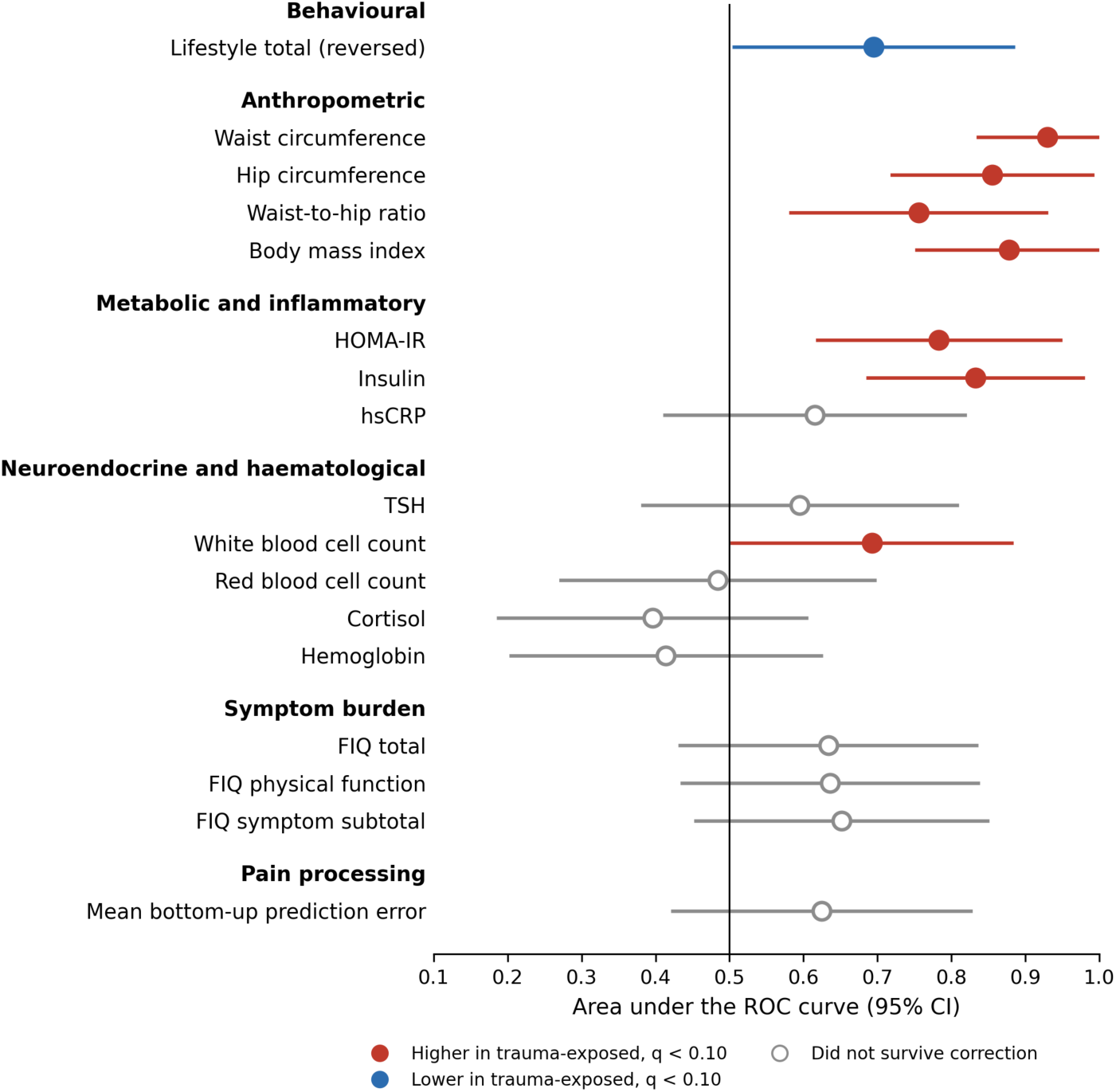
Separation of trauma-exposed and unexposed fibromyalgia patients. Areas under the receiver operating characteristic curve (AUC) with 95% confidence intervals for each measure as a classifier of childhood trauma exposure status (17 exposed, 13 unexposed; TSH n = 28). An AUC of .500 (vertical line) indicates no separation. Lifestyle total is plotted with its scoring direction reversed so that all AUCs above .500 denote measures that were higher, or for lifestyle poorer, in trauma-exposed patients. Filled coloured points mark measures surviving Benjamini-Hochberg correction at q < 0.10 across the 17 tests shown; red indicates higher values and blue lower values in the trauma-exposed group; grey open points did not survive correction. Standard errors were computed under the nonparametric assumption; upper bounds were constrained to 1.000. Abbreviations: FIQ, Fibromyalgia Impact Questionnaire; HOMA-IR, Homeostatic Model Assessment of Insulin Resistance; hsCRP, high-sensitivity C-reactive protein; TSH, thyroid-stimulating hormone.

**Table 6.** Separation of trauma-exposed and unexposed patients on clinical, metabolic, and behavioural measures.

| **Measure** | **AUC** | **95% CI** | ***p*** | ***q*** | **Direction with trauma** |
|---|---|---|---|---|---|
| *Behavioural* |  |  |  |  |  |
| **Lifestyle total** | **.695‡** | **.506 to .883** | **.043** | **.099** | **Lower** |
| *Anthropometric* |  |  |  |  |  |
| **Waist circumference** | **.930‡** | **.836 to 1.000** | **<.001** | **<.001** | **Higher** |
| **Hip circumference** | **.855‡** | **.719 to .991** | **<.001** | **<.001** | **Higher** |
| **Waist-to-hip ratio** | **.756‡** | **.583 to .928** | **.004** | **.011** | **Higher** |
| **Body mass index** | **.878‡** | **.753 to 1.000** | **<.001** | **<.001** | **Higher** |
| *Metabolic and inflammatory* |  |  |  |  |  |
| **HOMA-IR** | **.783‡** | **.619 to .947** | **.001** | **.003** | **Higher** |
| **Insulin** | **.833‡** | **.687 to .978** | **<.001** | **<.001** | **Higher** |
| hsCRP | .615 | .412 to .818 | .265 | .347 | - |
| *Neuroendocrine and haematological* |  |  |  |  |  |
| TSH | .595 | .382 to .807 | .382 | .432 | - |
| **White blood cell count** | **.692‡** | **.503 to .882** | **.046** | **.099** | **Higher** |
| Red blood cell count | .484 | .272 to .696 | .884 | .884 | - |
| Cortisol | .396 | .188 to .604 | .327 | .397 | - |
| Hemoglobin | .414 | .204 to .624 | .422 | .448 | - |
| *Symptom burden* |  |  |  |  |  |
| FIQ total | .633 | .433 to .834 | .192 | .296 | - |
| FIQ physical function | .636 | .436 to .836 | .183 | .296 | - |
| FIQ symptom subtotal | .652 | .454 to .849 | .132 | .250 | - |
| *Pain processing* |  |  |  |  |  |
| Mean bottom-up prediction error | .624 | .423 to .826 | .227 | .321 | - |

Values are areas under the receiver operating characteristic curve (AUC) for the separation of fibromyalgia patients with (n = 17) and without (n = 13) childhood trauma exposure, defined by the Childhood Trauma Questionnaire at the moderate-to-severe cut-offs (TSH n = 28). An AUC of .500 indicates no separation. Standard errors and significance were computed under the nonparametric assumption; the null hypothesis is a true area of .500. Because several measures separated the groups in the negative direction, the Direction with trauma column states whether values were higher or lower in trauma-exposed patients, and AUC values below .500 reflect measures that were lower in that group. The lifestyle total AUC is reported with its scoring direction reversed. The upper bounds of the waist circumference and body mass index intervals were constrained to 1.000. Several variables contained tied values between groups, so interval estimates are approximate.
‡ Survives Benjamini-Hochberg correction at q < 0.10, applied across the 17 measures shown; eight measures met this criterion, shown in bold.
Abbreviations: AUC, area under the curve; CI, confidence interval; FIQ, Fibromyalgia Impact Questionnaire; HOMA-IR, Homeostatic Model Assessment of Insulin Resistance; hsCRP, high-sensitivity C-reactive protein; TSH, thyroid-stimulating hormone.

### Exploratory analysis: metabolic and nociceptive correlates of symptom severity

In an exploratory analysis, we examined how trauma, metabolic burden, lifestyle, and prediction error responses related to one another and to symptom severity within the fibromyalgia sample (n = 29 with complete data; Figure 7). Effect sizes are reported as Pearson correlations with 95% confidence intervals, with the proportion of shared variance given as r².

**Figure 7.**
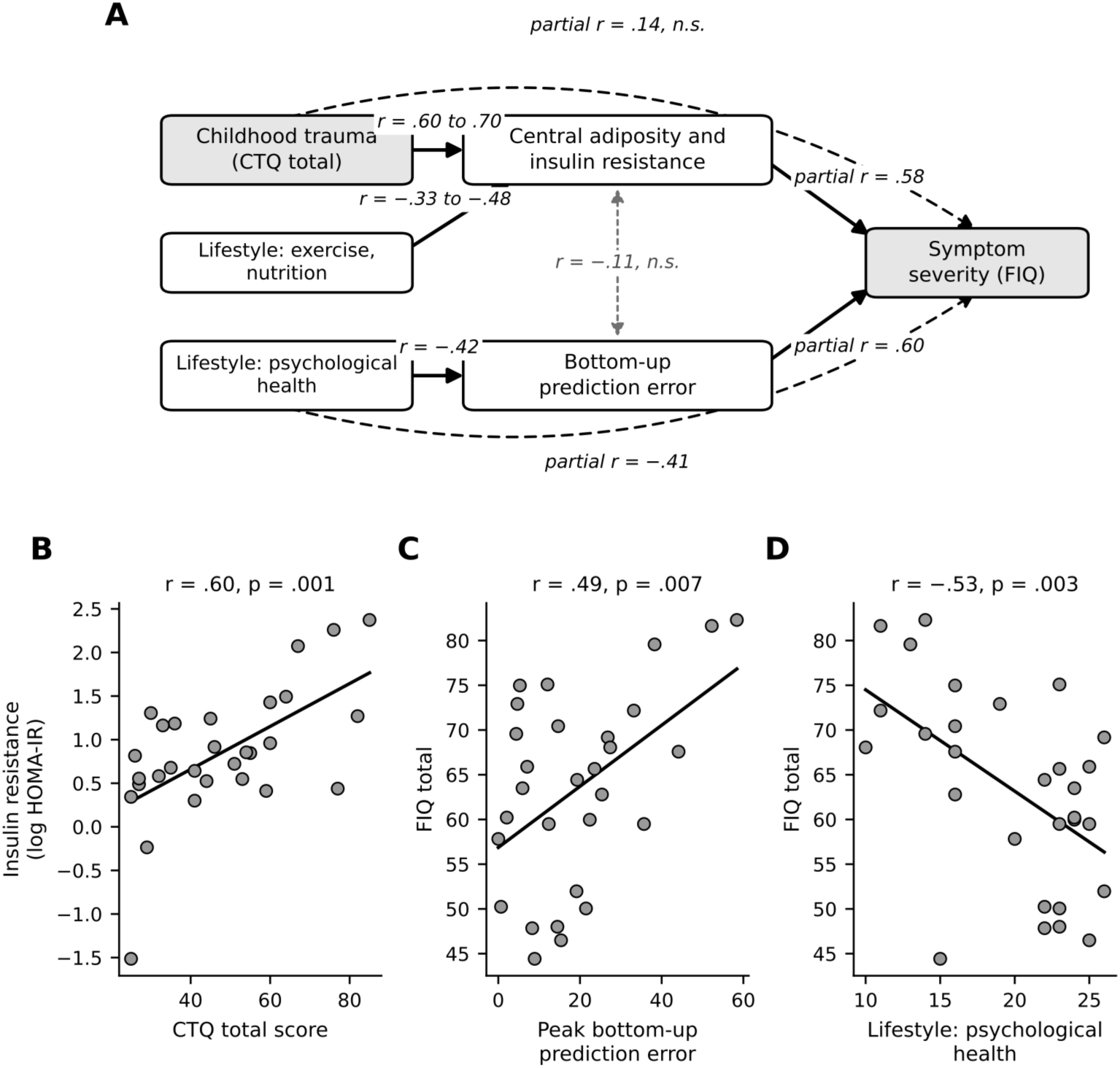
Exploratory analysis of metabolic and nociceptive correlates of fibromyalgia symptom severity. (A) Summary of associations observed among fibromyalgia patients with complete metabolic and task data (n = 29). Childhood trauma was associated with central adiposity and insulin resistance (r =.60 to .70), which was in turn associated with symptom severity (partial r =.58), whereas the direct association between childhood trauma and severity did not persist after adjustment for insulin resistance (partial r =.14, n.s.). Peak bottom-up prediction error was associated with severity independently of the metabolic measures (partial r =.60), and the two intermediate measures were unrelated to one another (r = −.11, n.s.). Lifestyle was associated with both sets of measures through distinct components: the health and exercise and nutrition subscales tracked body composition (r = −.33 to −.48), whereas the psychological health subscale tracked prediction error (r = −.42) and severity (partial r = −.41). Solid lines indicate associations significant at p <.05; dashed lines indicate associations that did not reach significance. The dashed double-headed line marks the absence of association between the two intermediate measures. Values are Pearson correlations or partial correlations as labelled. Arrow direction indicates the ordering implied by the allostatic load framework and does not denote causal or temporal precedence, which the cross-sectional design cannot establish. (B) Childhood trauma (CTQ total) and insulin resistance (log-transformed HOMA-IR). (C) Peak bottom-up prediction error and symptom severity (FIQ total). (D) Lifestyle psychological health subscale and symptom severity. Points represent individual patients and lines are least-squares fits. Abbreviations: CTQ, Childhood Trauma Questionnaire; FIQ, Fibromyalgia Impact Questionnaire; HOMA-IR, Homeostatic Model Assessment of Insulin Resistance.

Childhood trauma was associated with the metabolic measures (primary analysis, above; waist circumference r² = 0.49, insulin resistance r² = 0.36) but not with peak bottom-up prediction error (r = 0.16, 95% CI -0.22 to 0.49, p = 0.419).

The association between trauma and severity was attenuated when insulin resistance was taken into account. CTQ total was associated with FIQ total at trend level (r = 0.37, 95% CI-0.00 to 0.65, r² = 0.13, p = 0.052), and insulin resistance was associated with severity (r = 0.45, 95% CI 0.09 to 0.70, r² = 0.20, p = 0.015). The trauma-severity association was reduced to near zero when insulin resistance was controlled (partial r = 0.14, 95% CI-0.25 to 0.48, p = 0.491), whereas insulin resistance remained associated with severity when trauma was controlled (partial r = 0.30, 95% CI-0.08 to 0.61, p = 0.116).

Bottom-up prediction error was associated with severity independently of the metabolic measures. Peak bottom-up prediction error was associated with FIQ total (r = 0.49, 95% CI 0.15 to 0.72, r² = 0.24, p = 0.007) but was unrelated to insulin resistance (r =-0.11, 95% CI-0.46 to 0.27, p = 0.566), waist circumference (r =-0.06, p = 0.764), and lifestyle total (r =-0.05, p = 0.797). The two measures were unrelated to one another, and the association of each with severity was somewhat stronger when the other was controlled: peak bottom-up prediction error with severity at partial r = 0.60 (95% CI 0.30 to 0.80, r² = 0.36, p = 0.001), and insulin resistance with severity at partial r = 0.58 (95% CI 0.26 to 0.78, r² = 0.33, p = 0.001). Top-down threat bias was unrelated to severity (r =-0.11, p = 0.565) and to insulin resistance (r =-0.08, p = 0.672).

Lifestyle was associated with both sets of measures, through different components. The physical components tracked body composition, with lifestyle total correlating with waist circumference (r =-0.51, 95% CI-0.74 to-0.17, r² = 0.26, p = 0.005) and the health and exercise subscale with insulin resistance (r =-0.33, 95% CI-0.62 to 0.04, p = 0.081). The psychological health subscale was instead associated with the pain-processing measures, correlating with severity (r =-0.53, 95% CI-0.75 to-0.21, r² = 0.29, p = 0.003) and with peak bottom-up prediction error (r =-0.42, 95% CI-0.68 to-0.07, r² = 0.18, p = 0.022) but not with insulin resistance (r =-0.22, p = 0.258). Its association with severity persisted when prediction error was controlled (partial r =-0.41, 95% CI-0.68 to-0.05, p = 0.028).

These analyses were exploratory, conducted in a subsample with complete metabolic and task data, and reported without correction for multiple comparisons. Confidence intervals are wide throughout, reflecting the sample size, and the cross-sectional design does not permit inference about the ordering implied by the partial correlations.

Peak bottom-up prediction error was somewhat higher in patients with comorbid chronic back pain, and the contribution of comorbid pain conditions to prediction error responses warrants examination in a larger sample.

### Sensitivity analyses: medication and age

Medication burden, quantified with the Medication Quantification Scale^29^, varied substantially across patients (6.58 ± 4.62, range 0 to 16.6) but was unrelated to childhood trauma (r = 0.15, p = 0.38), insulin resistance (r = 0.09, p = 0.66), waist circumference (r = 0.14, p = 0.46), symptom severity (r =-0.12, p = 0.53), or peak bottom-up prediction error (r =-0.12, p = 0.42). Controlling for medication burden left the primary associations essentially unchanged, including childhood trauma with waist circumference (partial r = 0.70), with insulin resistance (partial r = 0.60), and peak bottom-up prediction error with symptom severity (partial r = 0.49).

Age (42.73 ± 11.42 years, range 18 to 70) was unrelated to childhood trauma (r = 0.06), insulin resistance (r =-0.10), waist circumference (r = 0.16), symptom severity (r =-0.13), or peak bottom-up prediction error (r =-0.09), although higher age was associated with higher pain threshold (r = 0.39, p = 0.007) and lower cortisol (r =-0.42, p = 0.021).

### Sensitivity analysis: patients with and without comorbid chronic back pain

Of the 48 women with fibromyalgia, 25 had fibromyalgia alone and 23 had comorbid chronic back pain. The two subgroups did not differ in age (42.32 ± 12.30 versus 43.17 ± 10.37 years, p = 0.80) or in symptom severity (FIQ total 64.11 ± 10.42 versus 61.93 ± 10.87, p = 0.65).

Trauma exposure did not differ between subgroups on any measure. CTQ total was 50.00 ± 17.51 in patients with fibromyalgia alone and 45.60 ± 17.12 in those with comorbid chronic back pain (d = 0.25, p = 0.47), and no CTQ subscale differed. Lifespan trauma exposure was somewhat higher in the comorbid group (BTQ 3.39 ± 2.81 versus 4.83 ± 4.55, d =-0.37, p = 0.22), as was ACE total (3.18 ± 2.29 versus 3.67 ± 2.81, p = 0.67), though neither were significant. The proportion classified as trauma-exposed did not differ (16 of the 22 patients with fibromyalgia alone and 9 of the 15 with comorbid back pain who completed the CTQ, Fisher p = 0.49).

Metabolic measures were higher in patients with fibromyalgia alone but none reached significance. Body mass index was 32.33 ± 7.98 versus 27.30 ± 5.02 kg/m² (d = 0.66, p = 0.07), hip circumference differed at trend level (d = 0.70, p = 0.05), and waist circumference was 105.27 ± 18.82 versus 95.31 ± 12.81 cm (d = 0.55, p = 0.13). Waist-to-hip ratio was identical in the two subgroups (0.91 in both, p = 0.90). Insulin resistance did not differ (HOMA-IR 3.10 ± 2.20 versus 2.65 ± 2.76, p = 0.70), nor did hsCRP (4.57 ± 6.24 versus 2.84 ± 2.12 mg/L, p = 0.28) or cortisol (298.18 ± 130.01 versus 318.75 ± 130.38 nmol/L, p = 0.72). These comparisons are constrained by an imbalance in blood sampling, which was completed by 22 of 25 patients with fibromyalgia alone but only 8 of 23 with comorbid chronic back pain.

Lifestyle total did not differ between patients with fibromyalgia alone versus those with comorbid back pain (148.67 ± 13.57 versus 159.25 ± 15.83, d =-0.72, p = 0.14), though this was again constrained by the same sample size imbalance.

Among pain measures, patients with or without comorbid back pain did not differ in pain threshold (p = 0.46), tolerance (p = 0.57), mean bottom-up prediction error (p = 0.93), or top-down threat bias (p = 0.83). Peak bottom-up prediction error was higher in patients with comorbid chronic back pain (26.23 ± 12.04 versus 20.00 ± 16.07, d =-0.43, U p = 0.07), but was the only measure approaching significance in a comparison with comparable subgroup sizes.

## Discussion

In this study of women with fibromyalgia, the primary analysis tested whether childhood trauma severity was associated with central adiposity and insulin resistance. Higher Childhood Trauma Questionnaire scores were associated with larger waist circumference and body mass index and with higher fasting insulin and insulin resistance, and these associations were largely unchanged after adjustment for adult lifestyle. Secondary and exploratory analyses, which involved a larger number of comparisons in a small sample, suggested three further patterns that require replication. Metabolic measures distinguished trauma-exposed from unexposed patients, and associations with metabolic measures were stronger for childhood than for lifespan trauma. Poorer lifestyle accompanied trauma exposure and larger waist circumference but was not associated with symptom severity or pain processing. Patients did not differ from controls in pain threshold or tolerance but reported greater pain when delivered heat exceeded the cued intensity, and the magnitude of this response was associated with clinical severity independently of metabolic measures.

We found that higher Childhood Trauma Questionnaire scores in our sample of fibromyalgia patients were associated with larger waist circumference, body mass index and with high fasting insulin, and insulin resistance. An association of body mass index and adult obesity has been identified in previous general population studies ^16,46^ in which longitudinal data show that adverse childhood experiences preceded weight gain ^17^. Its extension to fasting insulin and insulin resistance is consistent with the established pathway from adiposity to insulin resistance ^34^ and with allostatic load formulations in which early adversity produces cumulative metabolic dysregulation^15,24,41^. Meta-analytic studies have also found that adverse childhood experiences are associated with elevated risk of type 2 diabetes in adulthood ^33^. Both adult obesity and incident type 2 diabetes have been associated with the number of maltreatment types reported ^42^. In the Lifelines cohort, childhood sexual abuse predicted incident impaired glucose metabolism after adjustment for sociodemographic, health, and lifestyle covariates ^18^, a pattern that parallels our finding that lifestyle covariates did not account for the association between trauma and insulin resistance. Because childhood exposure necessarily precedes adult health behaviour, this pattern is consistent with lifestyle being a downstream correlate of the exposure rather than the source of its association with metabolic dysregulation. A parallel exists in psychiatry, where childhood adversity is associated with the major psychiatric disorders and insulin resistance is both prevalent and linked to poorer clinical outcomes ^12^. Waist circumference was associated with childhood trauma and distinguished trauma-exposed from unexposed patients somewhat more clearly than body mass index. In exploratory analyses, waist-to-hip ratio, but not waist circumference or body mass index, was associated with symptom severity before correction. These observations are tentative, but they would be in keeping with a role for visceral adiposity in the metabolic sequelae of obesity ^33,48^and with the opinion that body mass index alone is an insufficient measure of cardiometabolic risk^47^.

The stronger association of metabolic measures with childhood than with lifespan exposure is consistent with evidence that adversity during sensitive developmental periods carries distinct and more persistent consequences ^10,54^ and with prior systematic reviews linking childhood adversity to adult chronic pain ^11,28,35^.Obesity is present in roughly a third of patients with fibromyalgia and is associated with symptom severity ^20^. In the present sample, 16 of 30 patients (53%) met criteria for obesity (body mass index of 30 kg/m² or above) and 70% were above the healthy body mass index range. Recent reviews have proposed early-life stress as a shared vulnerability linking fibromyalgia to metabolic syndrome ^2^. Insulin resistance has been implicated in fibromyalgia previously^44^, and was common in our sample, affecting 63% of patients. However, insulin resistance in our sample was concentrated amongst those reporting greater childhood maltreatment. If replicated, this would suggest that insulin resistance in fibromyalgia may mark a trauma-exposed subgroup rather than characterising the fibromyalgia syndrome as a whole. The presence of biologically dissociable subgroups within the population of people with fibromyalgia may offer one account of the inconsistency that characterizes the fibromyalgia biomarker literature. Systematic reviews of blood-based and stress-related biomarkers report high variability and no marker with sufficient diagnostic accuracy ^7,37^. If abnormalities concentrate in a subgroup defined by an exposure that most studies do not measure, sample-level comparisons will yield unstable results, with effect sizes depending on the unmeasured proportion of trauma-exposed participants in each sample. The present study is itself a sample-level comparison drawn from a single site, and the estimates reported here therefore require replication in larger and more representative samples before the subgroup structure can be regarded as established.

If confirmed in larger samples, these findings would point to a practical sequence for identifying a metabolically burdened subgroup in routine care. A brief childhood trauma screen such as the CTQ short form, a lifestyle questionnaire, and waist circumference can all be obtained at an initial consultation, and in this sample waist circumference and body mass index separated trauma-exposed from unexposed patients with areas under the curve above 0.85, and lifestyle score did so more modestly (area under the curve 0.70). Patients who report childhood maltreatment, score low on lifestyle, or have an elevated waist circumference may be those in whom fasting glucose and insulin are most likely to reveal insulin resistance, so blood testing might be prioritised in this subgroup rather than applied uniformly. Because insulin resistance precedes type 2 diabetes and is associated with vascular disease and dementia, early detection in this group could in principle reduce long-term illness burden. Waist circumference provides information about cardiometabolic risk that is independent of and additive to body mass index, and has been recommended for routine clinical measurement on that basis ^46^. The direction of inference matters: these measures should be used to prompt metabolic testing, and not in reverse to infer trauma history from physical or biochemical findings. The lifestyle components that tracked the metabolic phenotype, health and exercise and nutrition, are modifiable in a way that the exposure itself is not, and interventions directed at physical activity, nutrition, and weight management in this subgroup would address factors that were associated with insulin resistance in this sample, although whether such interventions alter symptom severity remains to be tested.

In exploratory analyses, symptom severity was associated with the magnitude of the bottom-up prediction error response, the increase in reported pain when the delivered stimulus violated the intensity signalled by the cue. This accords with predictive processing accounts in which perception reflects precision-weighted integration of prior expectation with sensory evidence ^25,39,51^. It also aligns with our previous work using this paradigm, demonstrating that schema-based threat predictions bias pain perception ^3,4,38,44,59–62^ and that abnormalities in pain modulation pathways underlie the association with chronic pain severity ^3,53,58,60^. Our current findings are also consistent with prior reports of abnormal expectancy processing in fibromyalgia using other paradigms, including attenuated anticipatory electrophysiological responses with no modulation of laser-evoked potentials by predictive cues ^6^and dysfunctional dorsolateral prefrontal activation during pain anticipation that predicts subsequent pain experience^49^. Fibromyalgia symptom severity was unrelated to top-down threat bias, which in our previous studies has mapped onto network segregation and structural connectivity in healthy participants ^4,44^. Persons with fibromyalgia and controls did not differ in pain threshold or tolerance, and post-hoc differences at individual cue intensities were confined to the mismatched conditions, which suggests, without establishing, that group differences were most evident when expectations were violated. Our exploratory analyses also suggested that prediction error responses and metabolic burden were unrelated to one another and that each was associated with symptom severity independently of the other. If this pattern holds in larger samples, it would have implications for phenotyping strategies in fibromyalgia. Efforts to define subgroups typically rely on one type of measure, whether symptom profiles, quantitative sensory testing, or, as here, biomarkers, and assume that a subgroup defined on one axis will also differ on the others. Our preliminary findings suggest that this assumption may not hold. The metabolic phenotype linked to childhood trauma did not explain the exaggerated prediction error response, so the two may be separate dimensions along which patients vary, and a given patient may sit high on either, both, or neither. A subgroup defined by metabolic burden could therefore be heterogeneous with respect to pain processing, and one defined by pain processing would be heterogeneous with respect to metabolic risk. Phenotyping that samples several such dimensions together, rather than any one alone, may be more likely to yield subgroups that are stable across measures and useful for selecting treatment, since an intervention aimed at one dimension would not be expected to act on the other.

Limitations: The design is cross-sectional, so the ordering implied by our analyses cannot be established, and the partial correlations reported are descriptive rather than estimates of mediation. The sample was small and single-site, and was powered to detect only large associations. The secondary and exploratory analyses involved many comparisons in this small sample, and although correction was applied within stated families, the stability of individual correlations cannot be assessed from these data. We have therefore restricted inference to the primary analysis and regard the remaining findings as hypothesis-generating. It was restricted to women, so the findings cannot be generalised to men with fibromyalgia, in whom the relations among trauma exposure, body composition, and metabolic function may differ. Cortisol was measured at a single time point, which cannot characterize diurnal regulation. Blood samples and trauma measures were not obtained from all controls, so their prevalence in fibromyalgia could not be compared directly with a matched control group. Trauma exposure was assessed by retrospective self-report, which is subject to recall effects that may correlate with current symptom burden. Analyses involving adverse childhood experiences (ACE) were conducted in a subset too small to support inference.

Conclusion: In this sample of women with fibromyalgia, childhood trauma severity was associated with central adiposity and insulin resistance independently of adult lifestyle. If confirmed, patients reporting childhood maltreatment or with elevated waist circumference may warrant screening for insulin resistance.

## Acknowledgements

The authors thank all participants who took part in the experiments.

We would like to acknowledge our funding sources: NSHA Fibromyalgia Research Grant. the Canadian Institutes of Health Research (CIHR) Project Grant, the Nova Scotia Health Authority (NSHA) Establishment Grant. The Natural Sciences and Engineering Research Council of Canada (NSERC) Discovery Grant, the Canada Research Chairs Program, the John R. Evans Leaders Fund (JELF) from the Canada Foundation for Innovation (CFIT). John D. Fisk receives unrelated research funding from CIHR, MS Canada, and US Department of Defense

The authors declare no conflicts of interest.

## References

1. Afari N, Ahumada SM, Wright LJ, Mostoufi S, Golnari G, Reis V, Cuneo JG: Psychological trauma and functional somatic syndromes: A systematic review and meta-analysis. Psychosom Med [Internet] 76:2–11, 2014 [cited 2026 Feb 22]. Available from: https://journals.lww.com/bsam/fulltext/2014/01000/psychological_trauma_and_functional_somatic.2.aspx

2. Alciati A, Cracò F, Burgio A, Pezzano A, Atzeni F: Fibromyalgia and metabolic syndrome: prevalence, potential shared pathophysiological mechanisms and non-pharmacological treatment strategies. Clin Exp Rheumatol Clinical and Experimental Rheumatology S.A.S.; 44:1188–98, 2026.

3. Aleali A, Hashmi MA, Friedman A, Beaupre I, Cane D, Hashmi JA: Pain-regulation circuitry as a predictor of chronic pain phenotypes. bioRxiv [Internet] Cold Spring Harbor Laboratory;:2026.01.20.699535, 2026 [cited 2026 Feb 17]. Available from: https://www.biorxiv.org/content/10.64898/2026.01.20.699535v1

4. Aristi G, O’Grady C, Bowen C, Beyea S, Lazar SW, Hashmi JA: Top-down threat bias in pain perception is predicted by intrinsic structural and functional connections of the brain. Neuroimage 258:119349, 2022.

5. Arnold LM, Bennett RM, Crofford LJ, Dean LE, Clauw DJ, Goldenberg DL, Fitzcharles MA, Paiva ES, Staud R, Sarzi-Puttini P, Buskila D, Macfarlane GJ: AAPT Diagnostic Criteria for Fibromyalgia. Journal of Pain Churchill Livingstone Inc.; 20:611–28, 2019.

6. Barjola P, Peláez I, Ferrera D, González-Gutiérrez JL, Velasco L, Peñacoba-Puente C, López-López A, Fernandes-Magalhaes R, Mercado F: Electrophysiological indices of pain expectation abnormalities in fibromyalgia patients. Front Hum Neurosci Frontiers Media S.A.; 16:943976, 2022.

7. Beiner E, Lucas V, Reichert J, Buhai DV, Jesinghaus M, Vock S, Drusko A, Baumeister D, Eich W, Friederich HC, Tesarz J: Stress biomarkers in individuals with fibromyalgia syndrome: a systematic review with meta-analysis. Pain [Internet] Pain; 164:1416–27, 2023 [cited 2025 Sep 6]. Available from: https://pubmed.ncbi.nlm.nih.gov/36728497/

8. Benjaminit Y, Hochberg Y: Controlling the False Discovery Rate: A Practical and Powerful Approach to Multiple Testing. J R Stat Soc Series B Stat Methodol [Internet] Oxford Academic; 57:289–300, 1995 [cited 2026 Sep 1]. Available from: 10.1111/j.2517-6161.1995.tb02031.x

9. Bernstein DP, Stein JA, Newcomb MD, Walker E, Pogge D, Ahluvalia T, Stokes J, Handelsman L, Medrano M, Desmond D, Zule W: Development and validation of a brief screening version of the Childhood Trauma Questionnaire. Child Abuse Negl Pergamon; 27:169–90, 2003.

10. Bhutta ZA, Bhavnani S, Betancourt TS, Tomlinson M, Patel V: Adverse childhood experiences and lifelong health. Nat Med 29:1639–48, 2023.

11. Bussières A, Hancock MJ, Elklit A, Ferreira ML, Ferreira PH, Stone LS, Wideman TH, Boruff JT, Al Zoubi F, Chaudhry F, Tolentino R, Hartvigsen J: Adverse childhood experience is associated with an increased risk of reporting chronic pain in adulthood: a stystematic review and meta-analysis. Eur J Psychotraumatol [Internet] Eur J Psychotraumatol; 14:, 2023 [cited 2026 Feb 17]. Available from: https://pubmed.ncbi.nlm.nih.gov/38111090/

12. Clauw DJ: Fibromyalgia: a clinical review. JAMA [Internet] JAMA; 311:1547–55, 2014 [cited 2026 Feb 22]. Available from: https://pubmed.ncbi.nlm.nih.gov/24737367/

13. Coppens E, Van Wambeke P, Morlion B, Weltens N, Giao Ly H, Tack J, Luyten P, Van Oudenhove L: Prevalence and impact of childhood adversities and post-traumatic stress disorder in women with fibromyalgia and chronic widespread pain. European Journal of Pain [Internet] John Wiley & Sons, Ltd; 21:1582–90, 2017 [cited 2026 Sep 9]. Available from: https://onlinelibrary.wiley.com/doi/full/10.1002/ejp.1059

14. Danese A, McEwen BS: Adverse childhood experiences, allostasis, allostatic load, and age-related disease. Physiol Behav [Internet] Physiol Behav; 106:29–39, 2012 [cited 2026 Feb 22]. Available from: https://pubmed.ncbi.nlm.nih.gov/21888923/

15. Danese A, Tan M: Childhood maltreatment and obesity: systematic review and meta-analysis. Mol Psychiatry [Internet] Mol Psychiatry; 19:544–54, 2014 [cited 2026 Feb 23]. Available from: https://pubmed.ncbi.nlm.nih.gov/23689533/

16. De Rubeis V, Gonzalez A, Tarride JÉ, Griffith LE, Anderson LN: A longitudinal study evaluating adverse childhood experiences and obesity in adulthood using the Canadian Longitudinal Study on Aging (CLSA). Int J Epidemiol [Internet] Oxford Academic; 52:1100–11, 2023 [cited 2026 Feb 20]. Available from: 10.1093/ije/dyad054

17. Deschênes SS, Nearchou F, McInerney A, Schmitz N, Pouwer F, Nouwen A: Childhood maltreatment and the risk of impaired glucose metabolism or type 2 diabetes in young adults: Findings from the Lifelines Cohort Study. J Health Psychol [Internet] SAGE Publications Ltd; 30:858, 2024 [cited 2026 Sep 1]. Available from: https://pmc.ncbi.nlm.nih.gov/articles/PMC11977822/

18. Dinzeo TJ, Thayasivam U, Sledjeski EM: The development of the Lifestyle and Habits Questionnaire-brief version: relationship to quality of life and stress in college students. Prev Sci [Internet] Prev Sci; 15:103–14, 2014 [cited 2026 Sep 1]. Available from: https://pubmed.ncbi.nlm.nih.gov/23417669/

19. D’Onghia M, Ciaffi J, Lisi L, Mancarella L, Ricci S, Stefanelli N, Meliconi R, Ursini F: Fibromyalgia and obesity: A comprehensive systematic review and meta-analysis. Semin Arthritis Rheum [Internet] Semin Arthritis Rheum; 51:409–24, 2021 [cited 2026 Sep 1]. Available from: https://pubmed.ncbi.nlm.nih.gov/33676126/

20. Esteghamati A, Ashraf H, Khalilzadeh O, Zandieh A, Nakhjavani M, Rashidi A, Haghazali M, Asgari F: Optimal cut-off of homeostasis model assessment of insulin resistance (HOMA-IR) for the diagnosis of metabolic syndrome: third national surveillance of risk factors of non-communicable diseases in Iran (SuRFNCD-2007). Nutr Metab (Lond) [Internet] Nutr Metab (Lond); 7:, 2010 [cited 2026 Sep 8]. Available from: https://pubmed.ncbi.nlm.nih.gov/20374655/

21. Felitti VJ, Anda RF, Nordenberg D, Williamson DF, Spitz AM, Edwards V, Koss MP, Marks JS: Relationship of childhood abuse and household dysfunction to many of the leading causes of death in adults: The adverse childhood experiences (ACE) study. Am J Prev Med [Internet] Am J Prev Med; 14:245–58, 1998 [cited 2026 Feb 17]. Available from: https://pubmed.ncbi.nlm.nih.gov/9635069/

22. Findeisen K, Guymer E, Littlejohn G: Neuroinflammatory and Immunological Aspects of Fibromyalgia. Brain Sci [Internet] Multidisciplinary Digital Publishing Institute (MDPI); 15:206, 2025 [cited 2025 Sep 6]. Available from: https://pmc.ncbi.nlm.nih.gov/articles/PMC11852494/

23. Finlay S, Roth C, Zimsen T, Bridson TL, Sarnyai Z, McDermott B: Adverse childhood experiences and allostatic load: A systematic review. Neurosci Biobehav Rev [Internet] Neurosci Biobehav Rev; 136:, 2022 [cited 2026 Feb 22]. Available from: https://pubmed.ncbi.nlm.nih.gov/35278597/

24. Friston K: Predictive coding, precision and synchrony. Cogn Neurosci [Internet] 3:238–9, 2012. Available from: http://www.ncbi.nlm.nih.gov/pubmed/24171746

25. García-Domínguez M: Fibromyalgia and Inflammation: Unrevealing the Connection. Cells 2025, Vol 14, Page 271 [Internet] Multidisciplinary Digital Publishing Institute; 14:271, 2025 [cited 2026 Feb 22]. Available from: https://www.mdpi.com/2073-4409/14/4/271/htm

26. Gayoso-Diz P, Otero-González A, Rodriguez-Alvarez MX, Gude F, García F, De Francisco A, Quintela AG: Insulin resistance (HOMA-IR) cut-off values and the metabolic syndrome in a general adult population: Effect of gender and age: EPIRCE cross-sectional study. BMC Endocr Disord [Internet] BioMed Central; 13:47-, 2013 [cited 2026 Sep 8]. Available from: https://link.springer.com/article/10.1186/1472-6823-13-47

27. Groenewald CB, Murray CB, Palermo TM: Adverse childhood experiences and chronic pain among children and adolescents in the United States. Pain Rep [Internet] Lippincott Williams and Wilkins; 5:e839, 2020 [cited 2026 Feb 17]. Available from: https://pmc.ncbi.nlm.nih.gov/articles/PMC7431222/

28. Harden RN, Weinland SR, Remble TA, Houle TT, Colio S, Steedman S, Kee WG, American Pain Society P: Medication Quantification Scale Version III: update in medication classes and revised detriment weights by survey of American Pain Society Physicians. J Pain [Internet] 6:364–71, 2005. Available from: https://www.ncbi.nlm.nih.gov/pubmed/15943958

29. Häuser W, Galek A, Erbslöh-Möller B, Köllner V, Kühn-Becker H, Langhorst J, Petermann F, Prothmann U, Winkelmann A, Schmutzer G, Brähler E, Glaesmer H: Posttraumatic stress disorder in fibromyalgia syndrome: prevalence, temporal relationship between posttraumatic stress and fibromyalgia symptoms, and impact on clinical outcome. Pain [Internet] Pain; 154:1216–23, 2013 [cited 2025 Sep 6]. Available from: https://pubmed.ncbi.nlm.nih.gov/23685006/

30. Häuser W, Wolfe F: Diagnosis and diagnostic tests for fibromyalgia (syndrome). Reumatismo [Internet] Page Press Publications; 64:194–205, 2012 [cited 2026 Feb 22]. Available from: http://www.ncbi.nlm.nih.gov/pubmed/23024964

31. Heim C, Newport DJ, Mletzko T, Miller AH, Nemeroff CB: The link between childhood trauma and depression: Insights from HPA axis studies in humans. Psychoneuroendocrinology Pergamon; 33:693–710, 2008.

32. Hotamisligil GS: Inflammation and metabolic disorders. Nature [Internet] Nature; 444:860–7, 2006 [cited 2026 Feb 23]. Available from: https://pubmed.ncbi.nlm.nih.gov/17167474/

33. Kahn SE, Hull RL, Utzschneider KM: Mechanisms linking obesity to insulin resistance and type 2 diabetes. Nature [Internet] Nature; 444:840–6, 2006 [cited 2026 Feb 23]. Available from: https://pubmed.ncbi.nlm.nih.gov/17167471/

34. Karimov-Zwienenberg M, Symphor W, Peraud W, Décamps G: Childhood trauma, PTSD/CPTSD and chronic pain: A systematic review. PLoS One [Internet] PLoS One; 19:, 2024 [cited 2025 Sep 6]. Available from: https://pubmed.ncbi.nlm.nih.gov/39213321/

35. Katsuki A, Sumida Y, Gabazza EC, Murashima S, Furuta M, Araki-Sasaki R, Hori Y, Yano Y, Adachi Y: Homeostasis model assessment is a reliable indicator of insulin resistance during follow-up of patients with type 2 diabetes. Diabetes Care [Internet] Diabetes Care; 24:362–5, 2001 [cited 2026 Sep 8]. Available from: https://pubmed.ncbi.nlm.nih.gov/11213893/

36. Kumbhare D, Hassan S, Diep D, Duarte FCK, Hung J, Damodara S, West DWD, Selvaganapathy PR: Potential role of blood biomarkers in patients with fibromyalgia: a systematic review with meta-analysis. Pain [Internet] Pain; 163:1232–53, 2022 [cited 2026 Jan 11]. Available from: https://pubmed.ncbi.nlm.nih.gov/34966131/

37. Lim M, O’Grady C, Cane D, Goyal A, Lynch M, Beyea S, Hashmi JA: Threat Prediction from Schemas as a Source of Bias in Pain Perception. J Neurosci [Internet] J Neurosci; 40:1538–48, 2020 [cited 2026 Feb 17]. Available from: https://pubmed.ncbi.nlm.nih.gov/31896672/

38. Löffler M, Levine SM, Usai K, Desch S, Kandić M, Nees F, Flor H: Corticostriatal circuits in the transition to chronic back pain: The predictive role of reward learning. Cell Rep Med [Internet] Cell Rep Med; 3:, 2022 [cited 2026 Apr 5]. Available from: https://pubmed.ncbi.nlm.nih.gov/35798001/

39. Matthews DR, Hosker JP, Rudenski AS, Naylor BA, Treacher DF, Turner RC: Homeostasis model assessment: insulin resistance and β-cell function from fasting plasma glucose and insulin concentrations in man. Diabetologia [Internet] Springer-Verlag; 28:412–9, 1985 [cited 2026 Sep 8]. Available from: https://link.springer.com/article/10.1007/BF00280883

40. McEwen B: Allostasis and Allostatic Load Implications for Neuropsychopharmacology. Neuropsychopharmacology 22:108–24, 2000.

41. Nadaraia T, Whittaker E, Kenyon I, Boonpor J, Zhou Z, Nakada S, Rochmawati ID, Celis-Morales C, Ward J, Rod NH, Pell JP, Minnis H, Hehlmann T, Ho FK, Mackay D: Childhood maltreatment, adulthood obesity and incident type 2 diabetes: a retrospective cohort study using UK Biobank. Int J Obes (Lond) [Internet] Springer Nature; 49:140, 2024 [cited 2026 Sep 1]. Available from: https://pmc.ncbi.nlm.nih.gov/articles/PMC11683003/

42. Nicholas M, Vlaeyen JWS, Rief W, Barke A, Aziz Q, Benoliel R, Cohen M, Evers S, Giamberardino MA, Goebel A, Korwisi B, Perrot S, Svensson P, Wang SJ, Treede RD: The IASP classification of chronic pain for ICD-11: chronic primary pain. Pain [Internet] Pain; 160:28–37, 2019 [cited 2026 Jan 11]. Available from: https://pubmed.ncbi.nlm.nih.gov/30586068/

43. Pak V, Hashmi JA: Top-down threat bias in pain perception is predicted by higher segregation between resting-state networks. Network Neuroscience 7:1248–65, 2023.

44. Pappolla MA, Manchikanti L, Andersen CR, Greig NH, Ahmed F, Fang X, Seffinger MA, Trescot AM: Is insulin resistance the cause of fibromyalgia? A preliminary report. PLoS One [Internet] Public Library of Science; 14:e0216079, 2019 [cited 2026 Jan 11]. Available from: https://pmc.ncbi.nlm.nih.gov/articles/PMC6502334/

45. Richardson AS, Dietz WH, Gordon-Larsen P: The association between childhood sexual and physical abuse with incident adult severe obesity across 13 years of the National Longitudinal Study of Adolescent Health. Pediatr Obes [Internet] Pediatr Obes; 9:351–61, 2014 [cited 2026 Feb 23]. Available from: https://pubmed.ncbi.nlm.nih.gov/24115589/

46. Ross R, Neeland IJ, Yamashita S, Shai I, Seidell J, Magni P, Santos RD, Arsenault B, Cuevas A, Hu FB, Griffin BA, Zambon A, Barter P, Fruchart JC, Eckel RH, Matsuzawa Y, Després JP: Waist circumference as a vital sign in clinical practice: a Consensus Statement from the IAS and ICCR Working Group on Visceral Obesity. Nat Rev Endocrinol [Internet] Nature Research; 16:177, 2020 [cited 2026 Sep 1]. Available from: https://pmc.ncbi.nlm.nih.gov/articles/PMC7027970/

47. Saltiel AR, Olefsky JM: Inflammatory mechanisms linking obesity and metabolic disease. J Clin Invest [Internet] J Clin Invest; 127:1–4, 2017 [cited 2026 Feb 23]. Available from: https://pubmed.ncbi.nlm.nih.gov/28045402/

48. Sandström A, Ellerbrock I, Tour J, Kadetoff D, Jensen K, Kosek E: Dysfunctional Activation of the Dorsolateral Prefrontal Cortex During Pain Anticipation Is Associated With Altered Subsequent Pain Experience in Fibromyalgia Patients. J Pain Churchill Livingstone; 24:1731–43, 2023.

49. Schnurr PP, Vielhauer MJ, Findler MN: BTQ: Brief Trauma Questionnaire. US Department of Vetrans Affairs 1:, 2009.

50. Seymour B, O’Doherty JP, Koltzenburg M, Wiech K, Frackowiak R, Friston K, Dolan R: Opponent appetitive-aversive neural processes underlie predictive learning of pain relief. Nat Neurosci [Internet] 8:1234–40, 2005. Available from: https://www.ncbi.nlm.nih.gov/pubmed/16116445

51. Sherman JJ, Turk DC, Okifuji A: Prevalence and impact of posttraumatic stress disorder-like symptoms on patients with fibromyalgia syndrome. Clin J Pain [Internet] Clin J Pain; 16:127–34, 2000 [cited 2026 Feb 22]. Available from: https://pubmed.ncbi.nlm.nih.gov/10870725/

52. Sunavsky A, Hashmi MA, Robertson JW, Veinot J, Hashmi JA: The nucleus accumbens-prefrontal connectivity as a predictor of chronic low back pain. Pain [Internet] Pain; 166:e363–77, 2025 [cited 2026 Jan 18]. Available from: https://pubmed.ncbi.nlm.nih.gov/40388641/

53. Teicher MH, Samson JA: Childhood maltreatment and psychopathology: A case for ecophenotypic variants as clinically and neurobiologically distinct subtypes. Am J Psychiatry [Internet] American Psychiatric Association; 170:1114, 2013 [cited 2026 Feb 17]. Available from: https://pmc.ncbi.nlm.nih.gov/articles/PMC3928064/

54. Tidmarsh L V., Harrison R, Ravindran D, Matthews SL, Finlay KA: The Influence of Adverse Childhood Experiences in Pain Management: Mechanisms, Processes, and Trauma-Informed Care. Frontiers in Pain Research 3:, 2022.

55. Úbeda-D’ocasar E, Díaz-Benito VJ, Gallego-Sendarrubias GM, Valera-Calero JA, Vicario-Merino Á, Hervás-Pérez JP: Pain and Cortisol in Patients with Fibromyalgia: Systematic Review and Meta-Analysis. Diagnostics [Internet] Multidisciplinary Digital Publishing Institute (MDPI); 10:922, 2020 [cited 2025 Sep 6]. Available from: https://pmc.ncbi.nlm.nih.gov/articles/PMC7698032/

56. Üçeyler N, Häuser W, Sommer C: Systematic review with meta-analysis: cytokines in fibromyalgia syndrome. BMC Musculoskelet Disord [Internet] BioMed Central Ltd.; 12:245, 2011 [cited 2026 Feb 20]. Available from: https://pmc.ncbi.nlm.nih.gov/articles/PMC3234198/

57. Veinot J, Cane D, Hashmi JA: Low working memory underpins the association between aberrant functional properties of pain modulation circuitry and chronic back pain severity. J Pain [Internet] J Pain; 28:, 2025 [cited 2025 Sep 5]. Available from: https://pubmed.ncbi.nlm.nih.gov/39892486/

58. Veinot J, Hashmi JA: Distinct contributions of post-traumatic stress and working memory to affective and sensory dimensions of chronic pain, with pain modulation as a shared mechanism. bioRxiv [Internet] Cold Spring Harbor Laboratory;:2026.08.14.744859, 2026 [cited 2026 Sep 1]. Available from: https://www.biorxiv.org/content/10.64898/2026.08.14.744859v1

59. Veinot J, Hashmi JA: Post-traumatic stress symptoms are associated with altered cognitive circuits and threat pathways in chronic pain. Pain, 2026.

60. Veinot J, Hashmi JA: Post-traumatic stress symptoms are associated with altered working memory circuits and periaqueductal gray pathways in people with chronic pain. Pain [Internet] Pain; 167:, 2026 [cited 2026 Sep 1]. Available from: https://pubmed.ncbi.nlm.nih.gov/42093181/

61. Wang S, Veinot J, Goyal A, Khatibi A, Lazar SW, Hashmi JA: Distinct networks of periaqueductal gray columns in pain and threat processing. Neuroimage 250:118936, 2022.

